# Spatial sequestration of HIV reservoir cells from CD8^+^ T cells fueled by self-sustained immune circuitry and tertiary lymphoid structure formation in the colon of people with HIV

**DOI:** 10.64898/2026.12.19.774663

**Authors:** Julia Prigann, Dario Boffelli, Alisa Dietl, Anna Ralser, Ludivine Grzelak, Antonio Rodriguez, Aditya Naik, Nadia R. Roan, Karin Pelka, Ophir D. Klein, Ma Somsouk, Melanie Ott

## Abstract

In people with HIV (PWH), the gut is a major viral reservoir and the site of chronic immune activation, often linked to impaired gut health and inflammation-induced comorbidities. However, how HIV infection continues to drive chronic immune activation, epithelial dysfunction and viral persistence despite decades of antiretroviral therapy (ART) remains unknown. To address this, we performed single-cell RNA sequencing and single cell-resolved spatial transcriptomics on gut biopsies from people with ART-controlled HIV and uninfected controls. Our results demonstrate persistent inflammatory signaling along the intestinal tract driven by IFN-γ and TNF, and accompanied by CD8^+^ T cell accumulation. In the small intestine, CD8^+^ T cells infiltrate existing gut-associated lymphoid tissue at local CXCR3 ligand-enriched sites, promoting a feed-forward loop of immune cell recruitment. In the large intestine, where organized lymphoid structures are largely absent, subepithelial CXCR3 ligand expression is associated with CD8^+^ T cell infiltration into epithelial stem cell niches and correlate with IFN-γ-induced stress signatures in adjacent colonocytes. Notably, the colonic mucosa of PWH contains tertiary lymphoid structures (TLS) spanning multiple maturation stages, from unstructured lymphocyte aggregates to mature lymphoid structures with distinct T and B cell zones defined by CCL19/CCL21 and CXCL13 gradients and active germinal centers. TLS remodel the surrounding tissue microenvironment, with adjacent crypts exhibiting aberrant regenerative gene signatures and irregular morphology consistent with chronic stem cell damage. Furthermore, rare HIV-p24^+^ cells within TLS are spatially separated from CD8^+^ T cells, suggesting that TLS may serve as sanctuary sites for HIV persistence in the gut. Together, these findings reveal unique site-specific remodeling of intestinal immune niches and identify colonic TLS as hubs linking chronic inflammation, epithelial dysfunction, and HIV persistence during ART.

## GRAPHICAL ABSTRACT

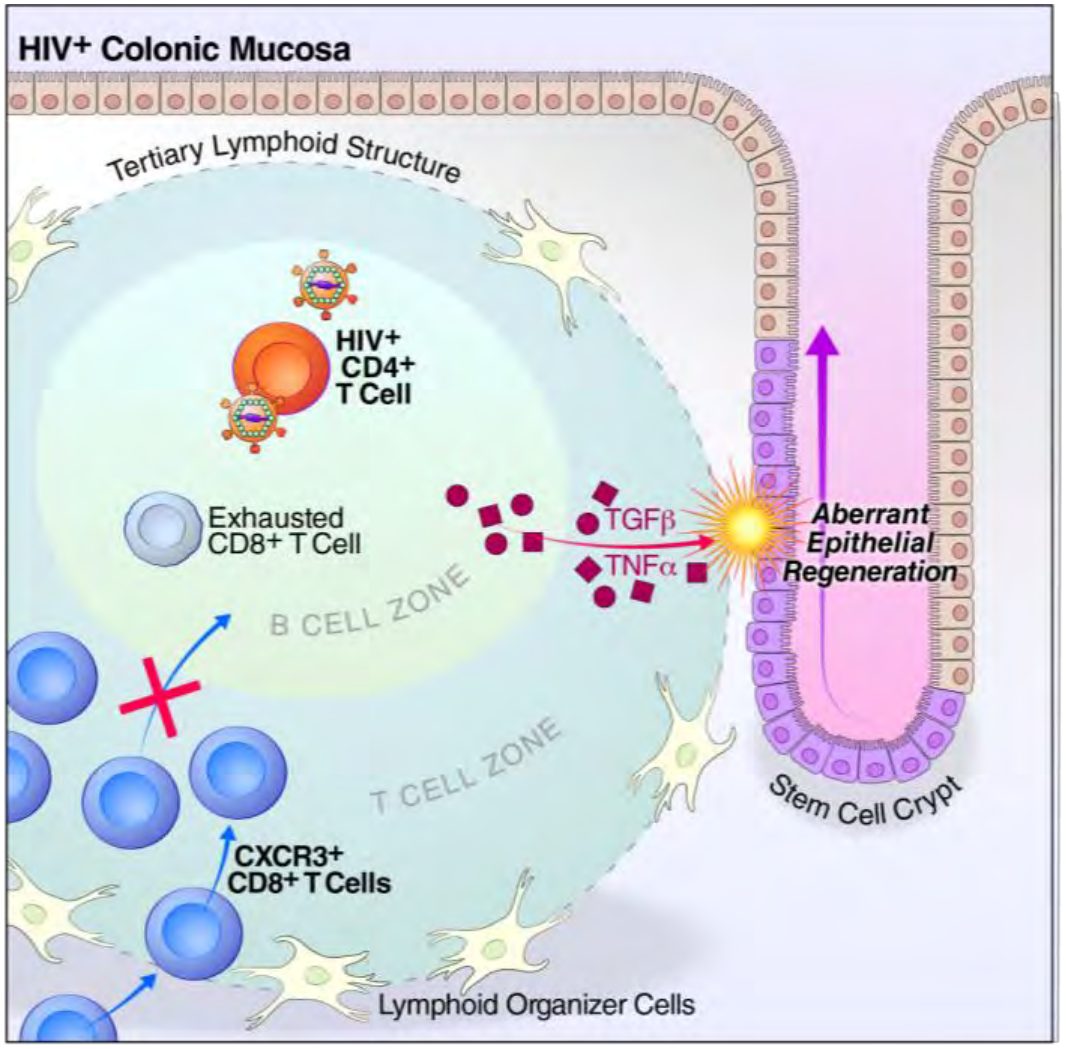

## INTRODUCTION

HIV infection fuels immune activation, which, even under chronic treatment, leads to the accelerated development of non-AIDS related comorbidities^1^. HIV stimulates immune activation through the production and secretion of viral proteins such as Tat^2^, gp120^3^ and nef^4^ during unchecked infection. Moreover, it maintains transcriptional and translational activity even under antiretroviral therapy (ART) due to the lack of transcriptional or translational inhibitors in current ART cocktails^5–7^. This transcriptionally and translationally active HIV reservoir is associated with systemic inflammation due to the continuous production of viral nucleic acids and antigens^8,9^.

Despite continuous immune activation, the host’s immune effector function against HIV is insufficient and fails to effectively eradicate remaining reservoir cells^10,11^. The precise mechanisms by which reservoir cells persist in the presence of a perpetually activated immune system and productive antigen presentation are of intense interest as they inform therapeutic strategies to eradicate HIV. Proposed mechanisms include CD8^+^ T cells dysfunction^12,13^, enhanced survival of reservoir cells^14,15^ and the escape of reservoir cells in deep tissues^16,17^ . However, the majority of studies rely on blood-derived reservoir and effector cells. The blood represents only one compartment of the body’s viral reservoir and does not allow for the investigation of physical interactions between viral reservoir and immune cells.

The gut is the largest immune compartment in the human body. It contains key sites for priming adaptive immune responses in the form of organized structures known as gut-associated lymphoid tissues (GALT) as well as individual innate and adaptive effector immune cells dispersed throughout the epithelial layer and the underlying connective tissue -the lamina propria -supporting immune surveillance and host defense^18^. But the intestinal tract is also a major site of HIV infection and infection-associated immune activation^19–21^. During acute HIV infection, the GALT undergoes more profound CD4^+^ T cell depletion than either the lymph nodes or peripheral blood, followed by apoptosis of follicular B cells and collapse of germinal centers in the small intestine^22–25^. This intestinal damage occurs within days of infection and is not preventable by early ART initiation^26^. Even after long-term treatment, recovery remains incomplete and chronic intestinal inflammation persists^27,28^ along with the formation of an extensive viral reservoir in the gut, previously associated with Th_17_ and T follicular helper cells^29–31^.

Here we asked a fundamental question: how does HIV infection sustain chronic intestinal immune activation, epithelial dysfunction and viral persistence decades after ART initiation? To address this question, we leveraged recent advances in single cell-resolved spatial transcriptomics technology, which allowed us to profile close to 1 million cells in their preserved spatial context in gut biopsies of two distinct anatomical sites (ileum and sigmoid colon) from people with HIV (PWH) on ART and HIV-negative individuals.

## RESULTS

### CD8^+^ T cell-mediated remodelling of lymphoid tissues in the ileum of people with HIV

To discover how the cell composition and cellular phenotypes in the intestinal mucosa change in treated HIV infection, we analyzed tissue samples from the ileum as a representative compartment of the small intestinal mucosa from PWH on ART and HIV-negative controls (n = 3 each). We performed droplet-based scRNA-seq of dissociated, fixed tissues and obtained 26 cell clusters corresponding to 13 distinct cell types, annotated on the basis of unique marker gene expression (**Fig. 1A, Fig S1A**). The proportion of T cells was higher in all HIV-positive samples than in controls (**Fig. 1B**). We also observed a marked increase in B cells in two HIV^+^ samples. The frequency of epithelial and stromal cells was similar across all samples, except for intestinal crypt cells, which were significantly reduced in abundance in HIV^+^ samples compared to controls (**Fig.1B**). T and B cells that expanded in the HIV^+^ ileum were the source of pro-inflammatory cytokine expression, mainly IFN-γ *and* TNF, whose downstream signaling was increased throughout most cell types (**Fig. 1C, Fig. S1B**). In addition, crypt-based epithelial and Paneth cells showed increased c-Myc signaling in HIV^+^ compared to control samples (**Fig. 1C)**.

**Figure 1.**
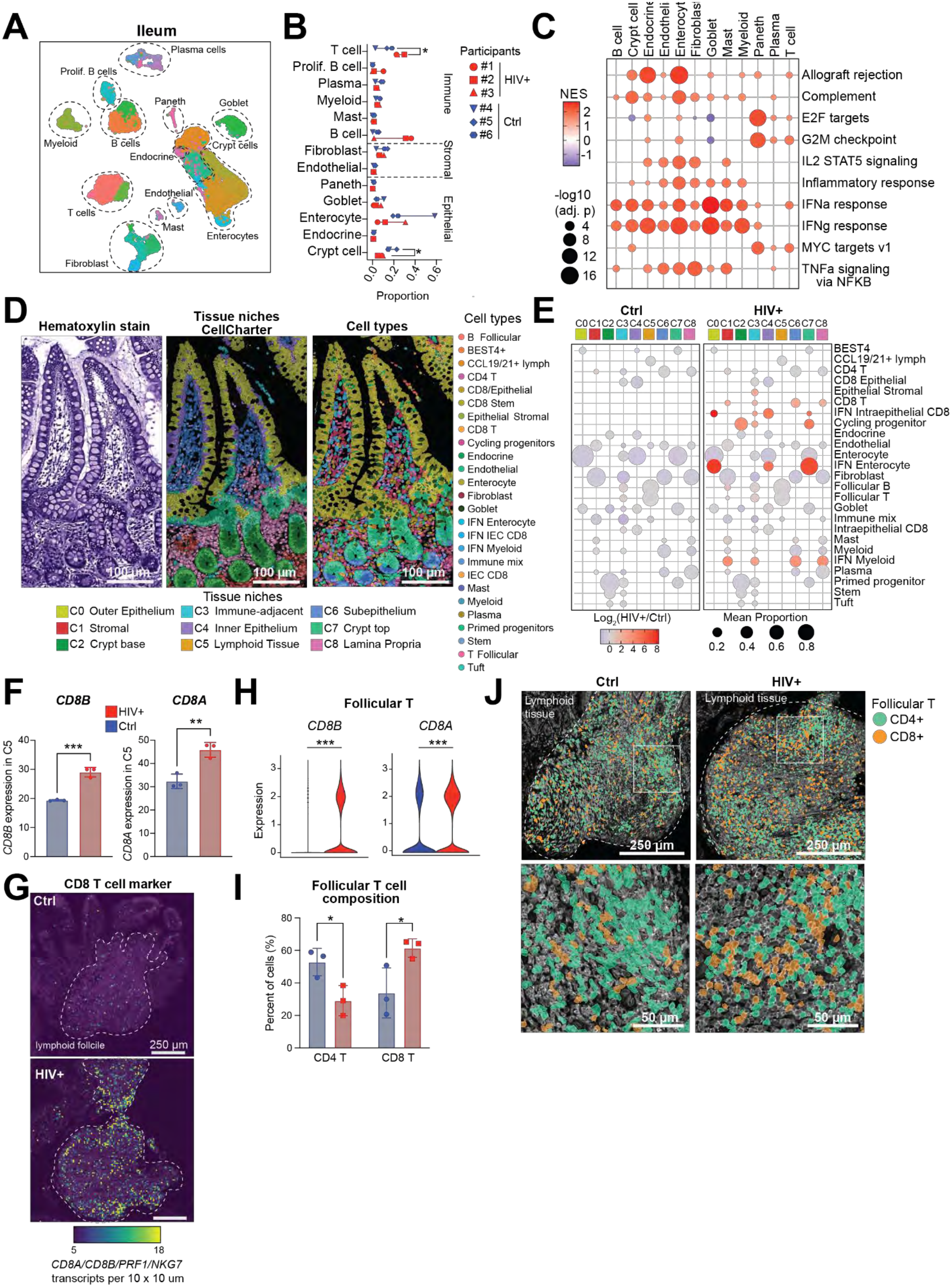
CD8^+^ T cell-mediated remodelling of lymphoid tissues in the ileum of people with HIV. **(A)** UMAP generated from scRNA-seq of tissue biopsies from the ileum of PLWH on long term ART (n = 3) and HIV-negative controls (n = 3). **(B)** Relative proportion of annotated cell types per sample (symbols). Statistical significance indicated by * p < 0.05 and was tested using normal-distributed unpaired t-testing. **(C)** Gene set enrichment analysis based on pseudobulk analysis of differential gene expression in individual cell types. The 10 most significantly enriched pathways were selected for display, color indicates the normalized enrichment score (NES), the size indicates the FDR-adjusted p value. Only values p.adj < 0.05 are shown. **(D)** Representative examples of ileal biopsies showing different histological tissue niches: following hematoxylin staining (left), colored by unbiased transcript- and cell type-based identification of spatial tissue niches (middle) or marker gene-based cell type annotation (right). **(E)** Cell type composition of tissue niches in Control and HIV^+^ samples. The dot size indicates the mean cell type proportion per tissue niche and the color indicates the differences between HIV^+^ to Control samples. **(F)** Average *CD8A* and *CD8B* transcript levels in the lymphoid tissue in control and HIV^+^ samples. Symbols represent individual donors, bars represent means and error bars indicate standard deviation. Statistical significance was tested using unpaired t-testing and indicated as ** p < 0.01, *** p < 0.001 . **(G)** Representative images of *CD8A/CD8B/PRF1/NKG7* transcript density in lymphoid tissue of a control and HIV^+^ sample. **(H)** Average *CD8A* and *CD8B* expression in follicular T cells in control and HIV^+^ samples. Statistical significance was tested using Wilcoxon rank-sum test and significance is indicated by *** p < 0.001. **(I)** Composition of the follicular T-cell cluster in control and HIV^+^ lymphoid tissues following subset analysis of the C5 tissue niche. Symbols represent individual donors, bars represent means and error bars indicate standard deviation. Statistical significance was tested using unpaired t-testing and is indicated by * p < 0.05. **(J)** Representative images of lymphoid tissue from control and HIV^+^ samples. CD4^+^ T cells are shown in green and CD8^+^ T cells in orange. White boxes in the upper panels indicate the regions magnified in the lower panels.

To assess the location of CD8^+^ T cells and cytokine signaling in the ileal mucosa, we used the 10x Genomics Xenium *in situ* spatial transcriptomics technology. Following standard preprocessing and quality controls, we analyzed a total of 307,692,528 transcripts across 422 selected genes and identified 480,986 individual cells from tissue biopsies from a total of 7 individuals (n = 3 ART-suppressed HIV^+^; n = 4 controls). Using CellCharter spatial clustering (see Methods), we identified 9 spatial neighborhoods closely resembling known intestinal tissue niches, including the epithelial layer, lamina propria (LP) or lymphoid tissue, and using unsupervised clustering, we identified a total of 25 cell types (**Fig. 1D, Fig. S2A-D**). The proportion of CD8^+^ T cells was globally higher in the stromal tissue (C1), immune-adjacent tissue (C3), subepithelium (C6) and lamina propria (C8) of the HIV^+^ samples (**Fig. 1E, Fig. S2E**). This increase of CD8^+^ T cells was paralleled by an increase, in the same tissue niches, of a specific subset of myeloid cells whose gene expression profile indicated recent exposure to IFN-γ (i.e. *GBP1*, *IFI27*, *CXCL9*, *CXCL10*, *ISG15*) and which we termed “IFN myeloid cells” (**Fig. 1E, Fig. S2F**). Similarly, a subset of IFN intraepithelial (IEC) CD8^+^ T cells was enriched in the epithelial layers (C0, C4) and the top of the crypt (C7), correlating with the presence of IFN-γ-exposed enterocytes in these niches (**Fig. 1E, Fig. S2F**). These findings demonstrate that CD8^+^ T cell-mediated IFN-γ signaling extends to all major tissue niches.

Surprisingly, despite the absence of a distinct CD8^+^ T cell population in the lymphoid tissue (C5), this niche showed the highest expression of *CD8A* and *CD8B* transcripts across all HIV^+^ samples, with consistently higher levels than in lymphoid tissue from control samples. (**Fig. 1F-G, Fig. S2G)**. The substantial *CD8A* and *CD8B* expression originated from the follicular T cell population (**Fig. 1H**). A more detailed analysis revealed that CD8^+^ T cells accounted for 61.4% of all follicular T cells in HIV^+^ lymphoid tissue, nearly double the 33.8% observed in controls (**Fig. 1I, Fig. S3A-C)**. CD8^+^ T cells occupied the same niches as CD4^+^ T cells in both HIV^+^ and control samples in T cell-rich regions of the lymphoid tissue (**Fig. 1J).**

Together, these findings demonstrate that inflammatory signaling in the small intestine is driven by an expansion of CD8^+^ T cells that populate every tissue niche but predominantly remodel the immune cell composition of the local lymphoid tissue.

### Sustained CD8^+^ T cell recruitment through CXCR3 ligand hotspots

The localized expression of CXCR3 ligands CXCL9, CXCL10 and CXCL11 at sites of inflammation promotes the chemotaxis of activated CD8^+^ T cells into inflamed tissues^32^.

In HIV^+^ samples, CXCR3 ligands were globally increased in the myeloid cell population and predominantly expressed in spatially-restricted hotspots within or adjacent to lymphoid tissues; these hotspots were absent in control samples (**Fig. 2A, Fig. S4, Fig. S5A-B**).

**Figure 2.**
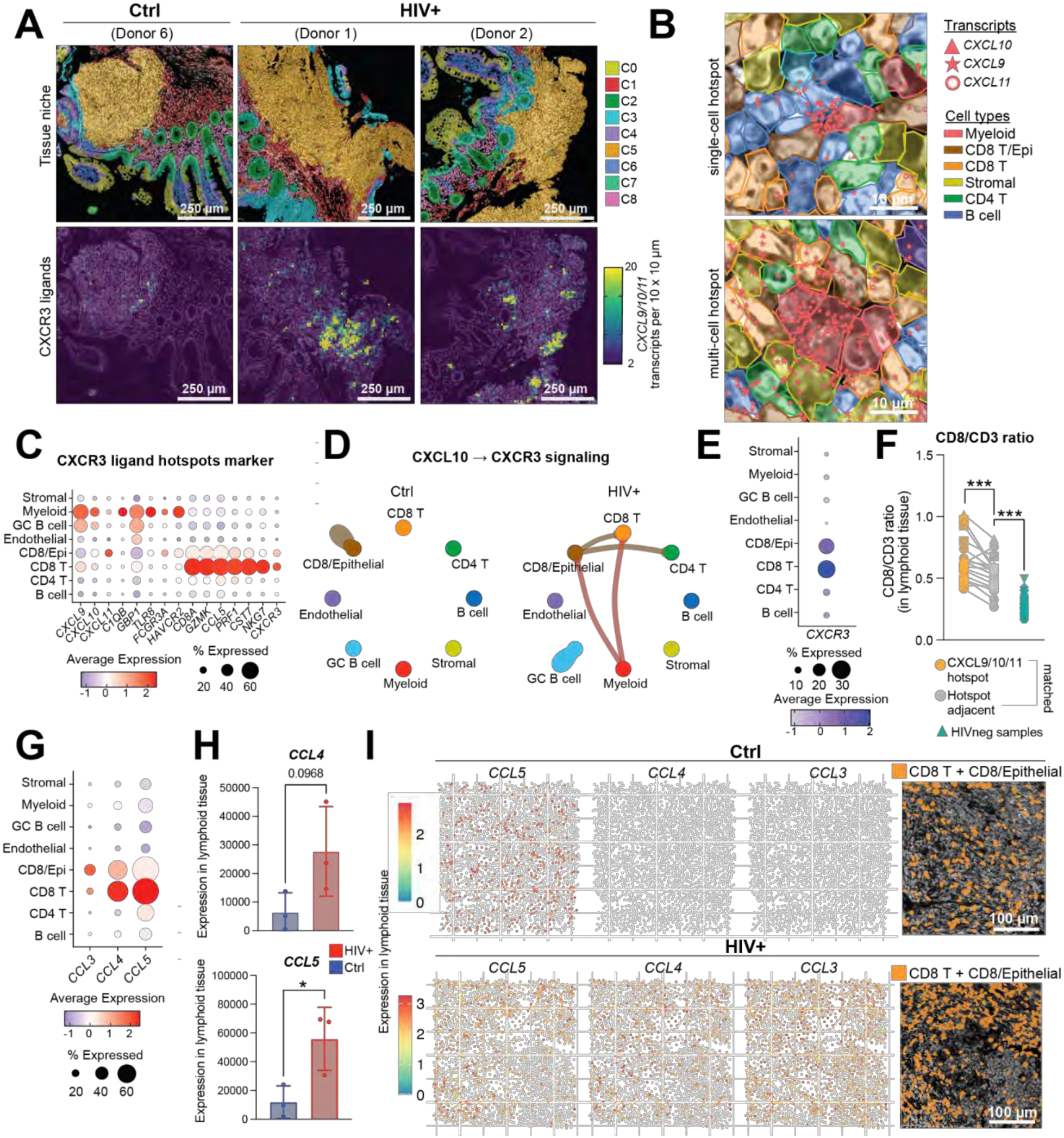
Sustained CD8^+^ T cell recruitment through CXCR3 ligand hotspots. **(A)** Representative images of lymphoid tissue and adjacent tissue niches (top) and density of CXCR3 ligands (CXCL9, CXCL10, CXCL11) within the same regions in control and HIV^+^ samples. **(B)** Representative images of a single-cell and multi-cell CXCL9/10/11 hotspot. Red symbols represent individual transcripts and lines indicate cell type borders with color representing cell types. **(C)** Dotplot showing scaled average expression of genes significantly enriched in CXCR3 ligand hotspots compared to hotspot-adjacent areas. The dot size indicates percent of cells expressing the gene and the dot color represents average expression level. **(D)** CXCL10 to CXCR3 cell-to-cell communication analyzed by SpatialChat in control and HIV^+^ selected lymphoid tissue regions. Each line indicates a communication avenue, with the thickness correlating with communication strength and color indicating the cell type expressing CXCL10. **(E)** Dotsplot showing scaled average expression of *CXCR3* in different lymphoid tissue cell types. The dot size indicates percent of cells expressing the gene and the dot color represents average expression level. **(F)** Average *CD8* to *CD3* transcripts ratio in CXCL9/10/11 hotspots compared to matched, hotspot-adjacent areas of the same HIV^+^ biopsy, and control lymphoid tissue. Individual symbols present areas tested (with n=8, n=7 and n=4 matched areas from three different HIV^+^ samples and n=12, n=5, n=8 areas from three different controls samples) Statistical significance indicated by *** p < 0.001 was tested using paired t-testing for matched areas and unpaired t-testing for comparison of HIV^+^ and control samples. **(G)** Dotsplot showing scaled average expression of *CCL3*, *CCL4* and *CCL5* in different lymphoid tissue cell types. The dot size indicates percent of cells expressing the gene and the dot color represents average expression level. **(H)** Average *CCL4* and *CCL5* expression in control and HIV^+^ lymphoid tissues. Symbols represent individual donors. Symbols represent individual donors, bars represent means and error bars indicate standard deviation. Statistical significance was tested using unpaired t-testing and is indicated by * p < 0.05. **(I)** Representative SpatialChat analysis of *CCL3*, *CCL4* and *CCL5* expression in lymphoid tissues of a Control and HIV+ sample next to a plot coloring all CD8^+^ and CD8/Epithelial cells from the same ROI.

Notably, in one HIV^+^ sample, CXCR3 ligand expression extended into regions of the inner epithelial and subepithelial layers, potentially indicating excessive inflammatory signaling (**Fig. S4**). CXCR3 ligands were expressed in IFN myeloid cells and were present in the center of all hotspots. In small hotspots, *CXCL9/10/11* expression originated from a single myeloid cell, but in larger hotspots, cytokine expression extended to other cell types (**Fig. 2B**). Compared to adjacent areas, CXCR3 ligand hotspots were enriched for markers of activated inflammatory macrophages (*C1QB*, *TLR8*, *FCGR3A*, *C1QA, HAVCR2*) and granzyme K (GZMK)^+^ CD8^+^ T cells (*GZMK*, *CD8A*, *NKG7*, *CST7*, *CCL5, CXCR3*) (**Fig. 2C**, **Fig. S5C-E**), suggesting myeloid cell-driven recruitment of T cells via CXCR3. In line with this hypothesis, spatially-resolved cell-cell communication analysis predicted increased CXCR3 signaling in HIV^+^ lymphoid tissues, driven by myeloid cells, and to a lesser extent CD8^+^ T cells (**Fig. 2D**). These observations support a model in which single inflammatory macrophages initiate a CXCR3 ligand hotspot that subsequently extends to neighboring cells attracting migration of CD8^+^ T cells as its main target based on CXCR3 receptor expression levels (**Fig. 2E**). Accordingly, in CXCR3 ligand hotspots the CD8/CD3 transcript ratio was higher than in the surrounding tissue (**Fig. 2F**). However, even non-hotspot areas in HIV^+^ lymphoid tissues had higher CD8/CD3 ratios than control samples, pointing towards an effect beyond the initial hotspots.

The increase of CD8^+^ T cells significantly altered the global cell-cell-communication network in HIV^+^ lymphoid tissues, driven by CD8^+^ T cell-mediated signaling (**Fig. S6A**). Specifically, signaling through *CCL3*, *CCL4*, and *CCL5* to CD4^+^ T cells was increased (**Fig. S6B**). These chemokines, produced primarily by CD8^+^ T cells, promote lymphocyte and macrophage recruitment to inflamed tissues by binding to CCR5 receptors (**Fig. 2G**). Average *CCL4* and *CCL5* expression was also increased in lymphoid tissue, consistent with the observed expansion of CD8^+^ T cells, but unlike the localized CXCR3 ligand expression, with a broad distribution across lymphoid tissues along sites of CD8^+^ T cell localization (**Fig. 2H-I**).

Collectively, our data indicate that spatially-restricted CXCR3 ligand hotspots in lymphoid tissues originate from inflammatory myeloid cells and initiate the infiltration of cytotoxic CD8^+^ T cells, which in turn produce signals for lymphocyte and macrophage recruitment fueling broad and sustained immune cell infiltration in the ileum of PWH.

### Colonic CD8^+^ T cells localize to epithelial and stem cell niches in people with HIV

Acute HIV infection profoundly remodels the GALT in the small intestine^21,22^, and our data indicate that GALT remains a major site of HIV-associated dysregulation and inflammation during long-term ART. However, viral reservoirs persist throughout the gut, including the ascending colon and rectum, whose immune architecture differs substantially from that found in the ileum^33^. To uncover site-specific differences in immune activation, we expanded our investigation to tissue samples from the sigmoid colon as a representative site of the colonic mucosa from the same participants.

In scRNA-seq analysis, we observed similar immune cell expansion in the colonic mucosa as in the ileum, but unlike in the ileum, mast cells, myeloid cells, and plasma cells, besides T cells, were also significantly increased in HIV^+^ samples (**Fig. 3A-B, Fig. S7A**). Similar to the ileum, the HIV^+^ colonic mucosa was also enriched for pro-inflammatory cytokine signaling driven by TNF, IFN-γ, and IFN-α, which were mainly produced from T and B cells (**Fig. 3C, Fig. S7B-C**).

**Figure 3.**
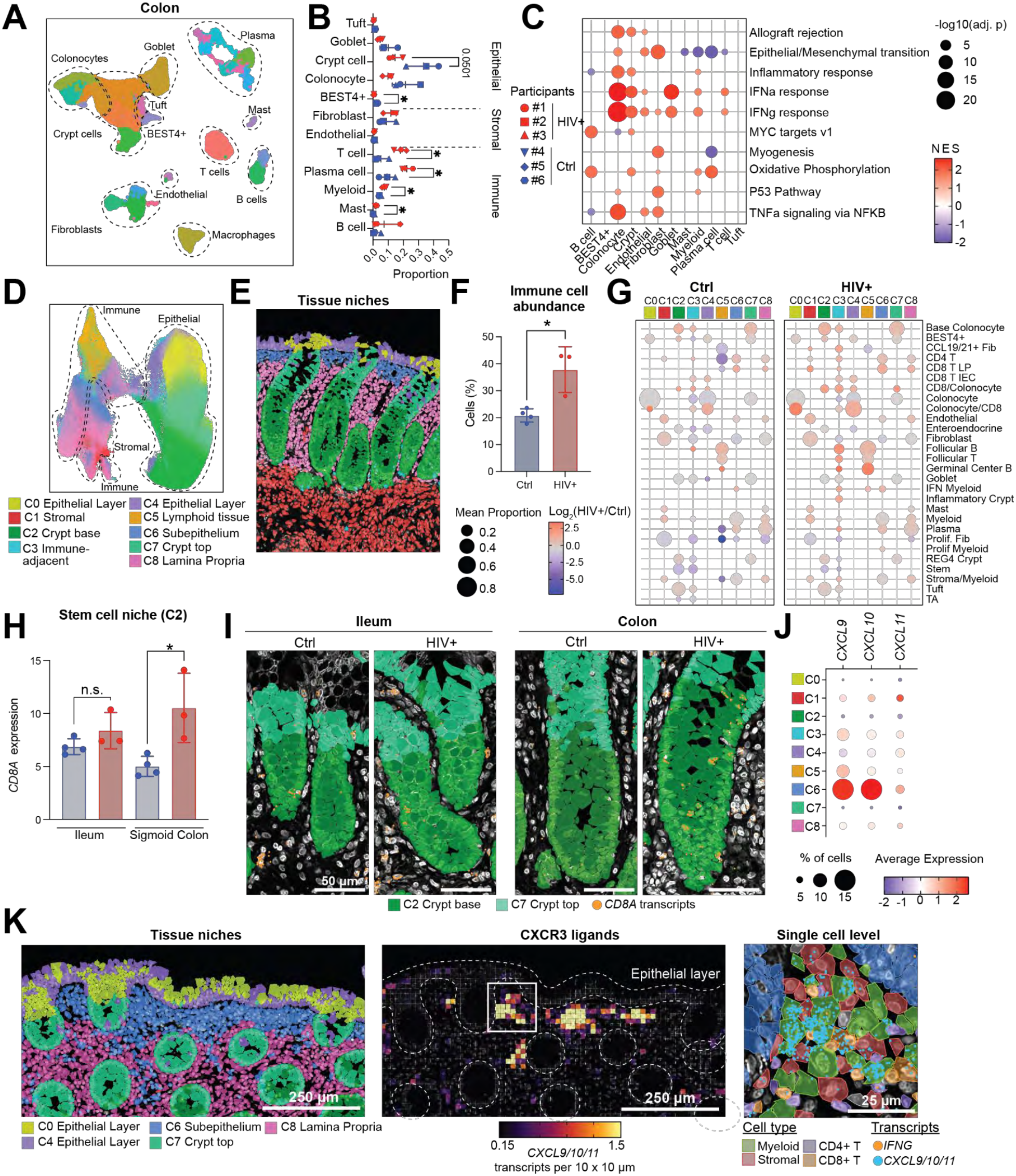
: Colonic CD8^+^ T cells localize to epithelial and stem cell niches in people with HIV. **(A)** UMAP generated from scRNA-seq of tissue biopsies from the sigmoid colon of PLWH on long term ART (n=3) and HIV-negative controls (n=3). **(B)** Relative proportion of annotated cell types per sample (symbols). Statistical significance indicated by * p < 0.05 using unpaired t-testing. **(C)** Gene set enrichment analysis based on pseudobulk analysis of differential gene expression in individual cell types. The 10 most significantly enriched pathways were selected for display, color indicates the normalized enrichment score (NES), the size indicates the FDR-adjusted p value. Only values p.adj < 0.05 are shown. **(D)** UMAP generated from Spatial Transcriptomics analysis of tissue biopsies from the sigmoid colon of PLWH on long term ART (n=3) and HIV-negative controls (n=4), colored by tissue niche. **(E)** Representative image of spatial transcriptomics analysis of a sigmoid colon biopsy. Colors indicate individual tissue niches. **(F)** Percentage of immune cell types per sigmoid colon sample analyzed by spatial transcriptomics. Individual symbols represent samples, bars represent means, error bars indicate standard deviation and statistical significance was tested by unpaired t-testing and is indicated by * p < 0.05. **(G)** Cell type composition of tissue niches in control and HIV^+^ samples. The dot size indicates the mean cell type proportion per tissue niche and the color indicates the differences between HIV^+^ to control samples. **(H)** Average *CD8A* and *CD8B* transcript levels in the C2 Stem Cell niche in the sigmoid colon and ileum biopsies of control and HIV^+^ samples. Symbols represent individual donors, bars represent means and error bars indicate standard deviation. Statistical significance was tested using unpaired t-testing and is indicated by * p < 0.05. **(I)** Representative images of epithelial crypts from ileum and sigmoid colon biopsies from Control and HIV+ samples, colored by tissue niche. Symbols (orange) indicate individual *CD8A* transcripts. **(J)** Dotplot showing scaled average expression of CXCR3 ligand in each tissue niche. The dot size indicates percent of cells expressing the gene and the dot color represents average expression level. **(K)** Representative images of sigmoid colon tissue from an HIV+ sample. The left panel shows tissue niches, the middle panel shows CXCR3 ligand transcript density, and the right panel shows a higher-magnification view with individual cell types and *IFNG*, *CXCL9*, *CXCL10*, and *CXCL11* transcripts indicated.

Spatial analysis yielded a total of 283,337,306 transcripts across 422 selected genes and identified 454,712 individual cells from a total of 7 individuals (n = 3 HIV^+^ ART-suppressed; n = 4 controls), organized in 9 tissue niches and consisting of a total of 28 cell types (**Fig. 3D-E, Fig. S8A-B**). Although the total fraction of immune cells was nearly doubled in HIV^+^ colon samples as compared to controls (37.8% versus 20.8%), mirroring the overall increase observed in ileal mucosa, we found pronounced differences in spatial organization of the invaded immune cells between the two anatomical sites (**Fig. 3F**)^33^. In the HIV^+^ colonic mucosa, *CD8A* transcripts and other CD8^+^ T cell markers sharply centered around the epithelial crypt (C2), harboring intestinal stem cells for continuous epithelial regeneration, while decreasing in the lymphoid tissues (C5), in striking contrast to what was observed in the ileal mucosa (**Fig. 3G-I, Fig. S9A-B**). CD8^+^ T cells were overall higher in HIV^+^ as compared to control samples throughout different colonic tissue niches, including IECs and CD8^+^ T cells in stromal and lamina propria niches (**Fig. 3G**), similar to what is observed in the ileum. When we investigated the signals recruiting CD8^+^ T cells to the epithelial crypt in HIV^+^ samples, CXCR3 ligands (CXCL9, CXCL10 and CXCL11) were again more abundant, but their expression was largely restricted to the myeloid cell-rich subepithelium (C6) (**Fig. 3J**). CXCR3 ligand expression was again centralized in hotspots containing one or more activated myeloid cells at their centers (**Fig. 3K**).

In summary, CD8^+^ T cells, following CXCR3 ligand recruitment, also accumulate in the HIV^+^ colonic mucosa despite ART. However, colonic CD8^+^ T cell distribution is markedly different from the ileum, localizing to the epithelial layer and crypt base, overall increasing the proportion of intraepithelial CD8^+^ T cells in HIV^+^ samples.

### Tertiary lymphoid structures formation in the colon of people with HIV

In addition to CD8^+^ T cells, CD4^+^ T cells, plasma cells, and follicular T and B cells were enriched in HIV^+^ samples, and a population of germinal center B cells was detected exclusively in two HIV^+^ biopsies (**Fig. 4A, Fig. S10A**). This indicated lymphoid tissue germinal center activity, although this is usually a feature only observed in the ileum. Indeed, immune cells in the HIV^+^ colonic mucosa were organized into multiple microscopically visible lymphoid structures within the lamina propria (**Fig. 4B**). When lymphoid structures form in non-lymphoid tissues as a result of inflammation or chronic antigen exposure, they are named tertiary lymphoid structures (TLS) and provide localized adaptive immunity^34,35^. Although some lymphoid structures were rarely observed in HIV^-^ biopsies, their number, size, and degree of organization were markedly increased in HIV^+^ biopsies (**Fig. 4C-D**). TLS in HIV^+^ biopsies showed multiple different stages of development, ranging from immature TLS with beginning T and B cell compartmentalization to fully developed TLS with germinal centers supporting B cell maturation (**Fig. 4E**, **Fig. S10B-F**). Expression of *CCL19* and *CCL21* from lymphoid organizer fibroblasts and *CXCL13* from follicular B and T cells suggest that these ligands recruit CCR7^+^ and CXCR5^+^ lymphocytes, respectively, to the developing niche (**Fig 4F, Fig. S10G**). Immature TLS showed overlapping *CCL19/CCL21* and *CXCL13* signaling, in agreement with broad immune cell aggregation guided by those cytokines preceding the structural organization of TLS (**Fig. 4G, Fig. S10G**)^36^. In contrast, in mature TLS, *CCL19*/*CCL21* and *CXCL13* signaling was spatially segregated, mirroring cytokine gradients in B cell follicles of secondary lymphoid organs (**Fig. 4H)**. Within the B cell follicle of mature TLS, a region lacking CXCL13 signaling was marked by high *CXCR4* and *MKI67* expression, consistent with polarization into a dark zone that supports B cell maturation (**Fig. 4I**). Lymphoid structures in control colon biopsies were predominantly composed of CD4^+^ T cells and lacked germinal center B cells, follicular T helper cells, and gene expression signatures associated with B cell activation (e.g., *PAX5*, *CD38*, *CD83*, *LRMP*, *TCL1A*, and *RGS13*), indicating that these structures represent loose lymphoid aggregates rather than mature TLS (**Fig. S1D-F**). Collectively, these observations support the notion that the colonic mucosa of PWH on ART harbors functional TLS-like lymphoid structures.

**Figure 4.**
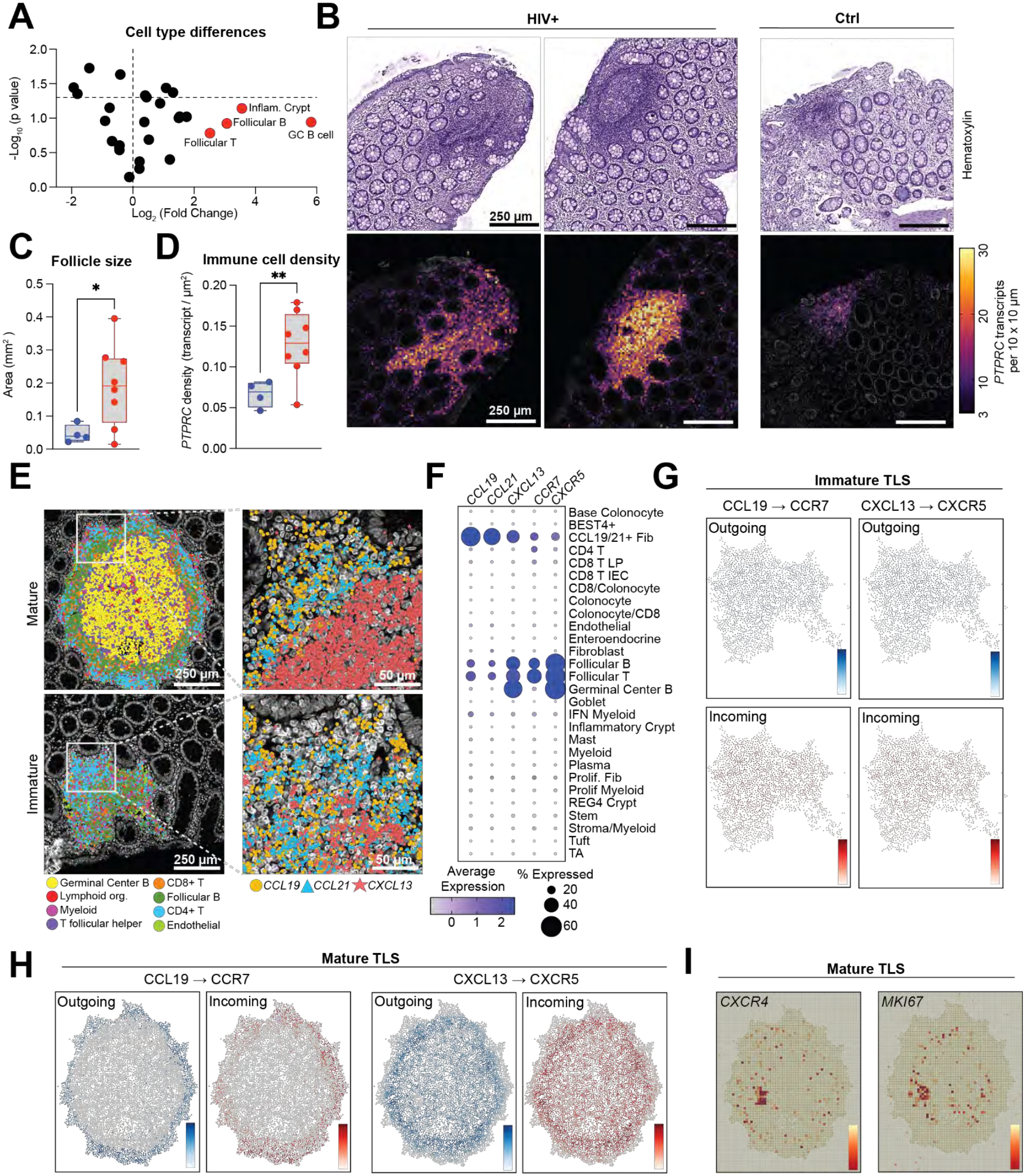
: Tertiary lymphoid structures formation in the colon of people with HIV. **(A)** Comparison of cell types in spatial transcriptomics analysis of sigmoid colon biopsies from controls and HIV^+^ samples. Shown are the Log_2_(Fold Change) and -Log_10_ (p values) for individual cell types. **(B)** Representative images of sigmoid colon tissue sections stained with Hematoxylin (top) or analyzed through spatial transcriptomics for CD45 (*PTPRC*) transcript density (bottom). **(C)** Size (in mm^2^) of identified lymphoid follicles in Control and HIV+ sigmoid colon samples. Each symbol represents one follicle. Statistical significance was tested by unpaired t-testing (n= 8 HIV^+^ areas and n=5 HIV^-^ areas) and is indicated by * p < 0.05. **(D)** Density of immune cells, as quantified by CD45 (*PTPRC*) transcript density per μm^2^ of the individual lymphoid follicles (n= 8 HIV^+^ areas and n=5 HIV^-^ areas) identified in control and HIV^+^ sigmoid colon samples. Statistical significance was tested by unpaired t-testing and is indicated by ** p < 0.01. **(E)** Representative images of a mature and immature lymphoid follicle from HIV^+^ sigmoid colon sample. Individual cells are colored according to their cell type (left) and symbols represent individual cytokines *CCL19*, *CCL21*, *CXCL13* (right). **(F)** Dotplot showing scaled average expression of indicated genes in sigmoid colon tissues. The dot size indicates percent of cells expressing the gene and the dot color represents average expression level. **(G)** SpatialChat analysis of representative immature TLS from HIV^+^ sigmoid colon samples. Shown in the spatial plots are the incoming and outgoing signaling strengths from CCL19 -CCR7 and CXCL13 -CXCR5 cell-to-cell communications. **(H)** SpatialChat analysis of representative mature TLS from HIV^+^ sigmoid colon samples. Shown in the spatial plots are the incoming and outgoing signaling strengths from CCL19 -CCR7 and CXCL13 -CXCR5 cell-to-cell communications. **(I)** Representative image of a mature TLS from a HIV^+^ sigmoid colon sample showing *CXCR4* and *MKI67* transcript density.

### Colonic TLS mark sites of aberrant epithelial regeneration

In line with existing literature reporting the cytotoxic effect of CD8^+^ T cells on intestinal epithelial cells in chronic inflammatory conditions, including HIV infection^37,38^, we observed epithelial stress signatures and loss of crypt-based cells at sites of CD8^+^ T cell accumulation in both HIV^+^ ileal and colonic samples (**Fig. 1E**. **Fig. 3F**). However, beyond these established signatures, we newly identified a distinct subpopulation of crypt-based progenitor cells within the TLS-adjacent niche (C3). This subpopulation was only found in HIV^+^ colonic samples and exhibited a bifunctional gene expression program, reflecting the progenitor cell lineage (*SOX9, MKI67, TOP2A, LEFTY1*) as well as inflammation-induced regeneration (e.g., *CLU, FZD7, CTNNB1, TNFAIP3,* and *CCL20*) (**Fig. 5A-B, Fig. S11A**)^39–41^. The presence of these “inflammatory” crypt cells and expression of their marker genes (*CCL20*, *SOX9*, *CTNNB1*) were spatially restricted to crypts proximal to TLS and declined sharply with increasing distance, underscoring the influence of TLS on this cell state (**Fig. 5C, Fig. S11B**).

**Figure 5.**
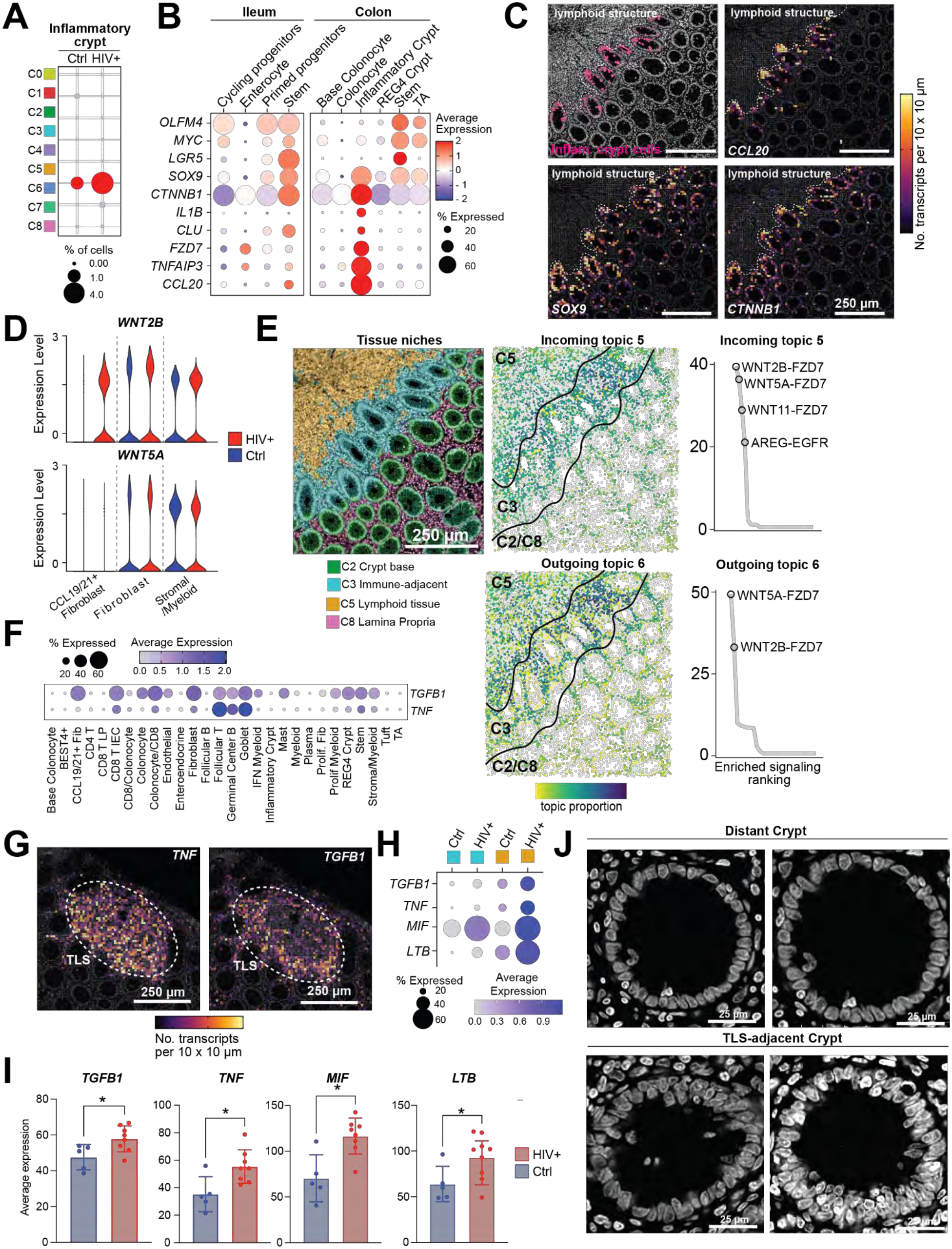
: Colonic TLS mark sites of aberrant epithelial regeneration. **(A)** Dotplot showing percentage of inflammatory crypt cells per tissue niche as mean in Control and HIV+ samples. **(B)** Dotplot showing scaled average expression of indicated genes in cell types from ileum and sigmoid colon tissues. The dot size indicates percent of cells expressing the gene and the dot color represents average expression level. **(C)** Representative image of a lymphoid structure and adjacent area from an HIV+ sigmoid colon tissue section. Shown are inflammatory crypt cells (pink) and transcript density of *CCL20*, *SOX9* and *CTNNB1*. **(D)** Average *WNT2B* and *WNT5A* expression in Fibroblast populations from Control and HIV^+^ samples. Statistical significance was tested using Wilcoxon rank-sum test and significance is indicated by *** p < 0.001. **(E)** SpatialChat analysis of cell-cell communication at the lymphoid structure and adjacent regions. The left panel shows tissue niche annotation for the region of interest. Analysis of incoming and outgoing signaling topics identified distinct communication patterns; one representative topic for each (Incoming 5 and Outgoing 6), overlapping the interface between the lymphoid structure and adjacent tissue, is displayed. Enriched signaling pathways associated with these topics are shown alongside. **(F)** Dotplot showing scaled average expression of cytokines in cell types from sigmoid colon tissues. The dot size indicates percent of cells expressing the gene and the dot color represents average expression level. **(G)** Representative image of a TLS from an HIV+ sigmoid colon sample. Shown are the transcript density of *TNF and TGFB1*. **(H)** Dotplot showing scaled average expression of cytokines in cell types from sigmoid colon tissues. The dot size indicates percent of cells expressing the gene and the dot color represents average expression level. **(I)** Average *TGFB1, TNF, MIF* and *LTB* transcript levels in lymphoid follicles from Control and HIV^+^ sigmoid colon samples. Symbols represent individual follicle areas (n= 8 HIV^+^ areas and n=5 HIV^-^ areas). Statistical significance was tested using unpaired t-testing and results are indicated as * p < 0.01. **(J)** Representative image of nuclear staining (DAPI) of TLS-adjacent and distant epithelial crypts from the same HIV^+^ sigmoid colon biopsy.

We noted that three of the defining marker genes of the inflammatory crypt population encode components of the Wnt signaling pathway, a key driver of epithelial regeneration. Those genes are the Wnt receptor *FZD7*, the signal transducer β-catenin (*CTNNB1*), and the Wnt-responsive transcription factor *SOX9*, suggesting enhanced responsiveness of this cell population to Wnt signaling. Wnt ligands are primarily expressed by fibroblasts, and *WNT2B,* a known ligand for FZD7^42^, was the one ligand significantly altered in HIV^+^ compared to control samples and primarily originated from TLS-supporting CCL19^+^/CCL21^+^ fibroblasts (**Fig. 5D, Fig. S11C**). Spatial CellChat analysis confirmed that the TLS-adjacent C3 niche is defined by Wnt signaling via FZD7, distinguishing it from more distal crypt regions (**Fig. 5E, Fig. S12**), and suggesting that fibroblasts may recruit immune cells to develop TLS and promote epithelial regeneration in nearby crypts via Wnt ligand expression.

Inflammatory crypt cells also expressed genes consistent with recent cytokine exposure, including *CCL20* and *TNFAIP3,* both TNF-inducible genes, and *CLU,* induced by TGFβ, indicating local activity of immuno-modulatory cytokines previously linked to epithelial regeneration^41,43,44^. Consistent with this notion, *TNF* was highly expressed in TLS-resident follicular lymphocytes in HIV^+^ samples, pointing to these cells as the primary source of TNF in colonic mucosa (**Fig. 5F-H**). In contrast, *TGFB1* was expressed by multiple immune cell types distributed throughout the tissue, but was selectively elevated in the C3 and C5 niches of HIV^+^ samples (**Fig. 5F-H**). In addition to *TGFB1* and *TNF*, *MIF* and *LTB* were significantly increased in HIV^+^ TLS compared to control samples, contributing to immune modulation of TLS-adjacent epithelial cells (**Fig. 5H,I**). In support of this model, we found crypts in close vicinity of TLS showed visible architectural restructuring as compared to TLS-distant crypts within the same tissue section (**Fig. 5J**).

In summary, we identified TLS as a unique source of immuno-modulatory cytokines and Wnt ligands that may explain the dual inflammatory and regenerative phenotype in nearby epithelial crypts and the dysbalanced epithelial homeostasis in the HIV^+^ colonic mucosa.

### Colonic TLS foster HIV persistence and immune dysregulation

Because TLS form in response to chronic antigen stimulation^45^, we assessed whether colonic TLS in PWH harbored HIV-infected reservoir cells persisting despite ART. As HIV sequences were not included in our Xenium probe cocktail, we performed immunostaining for the viral p24 antigen and identified HIV-p24^+^ cells in the colonic mucosa from PWH. Notably, all HIV-p24^+^ cells we detected in the colon were localized within or adjacent to TLS (**Fig. 6A**).

**Figure 6.**
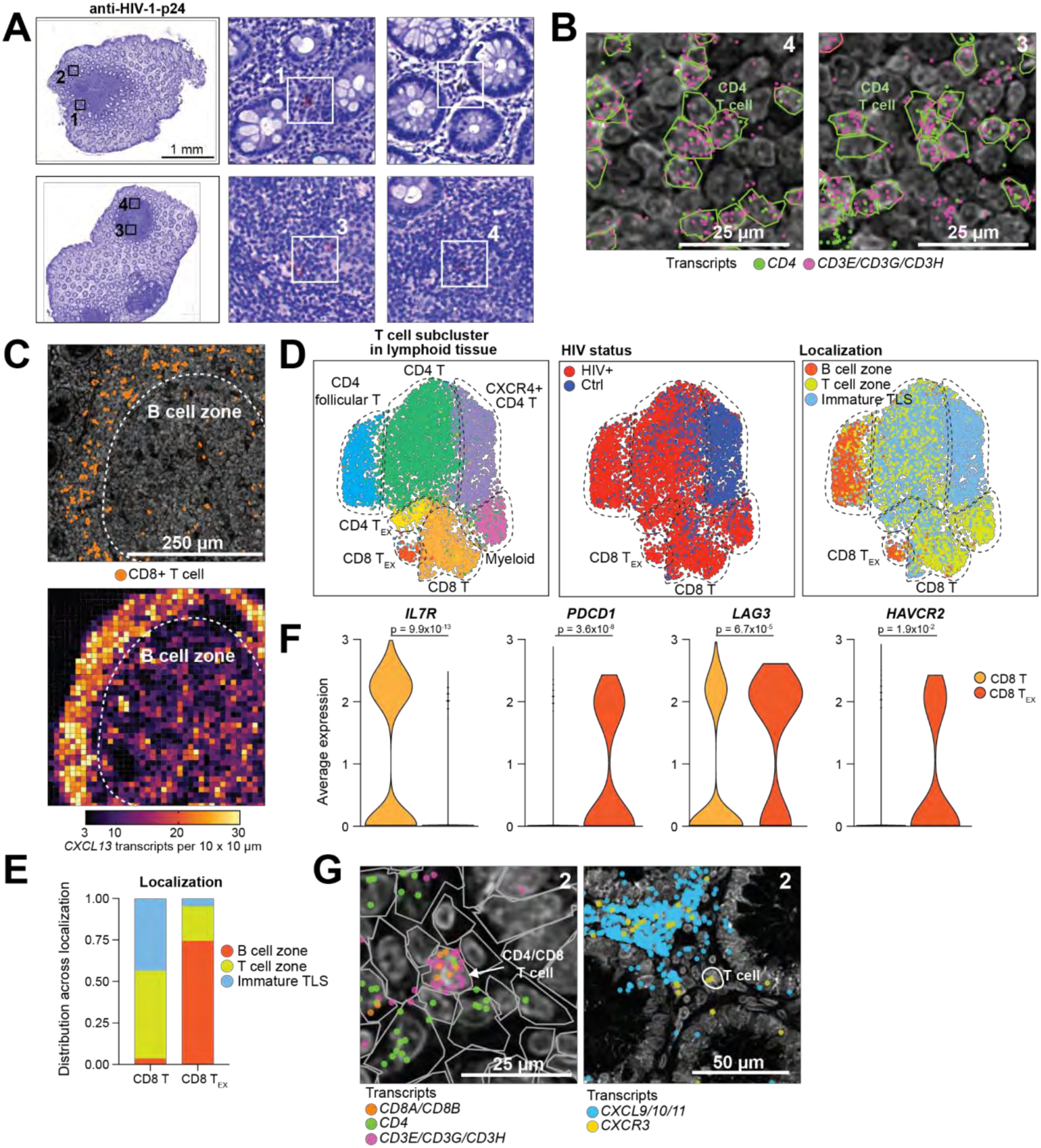
: Colonic TLS foster HIV persistence and immune dysregulation. **(A)** H&E staining of sigmoid colon biopsy section with anti-HIV-p24 antibodies. Areas with positive staining are numbered and magnified. **(B)** Magnified view of HIV-1 p24^+^ areas 3 and 4 analyzed by spatial transcriptomics. Follicular T cells are indicated by green lines and *CD3E/CD3G/CD3H*, and *CD4* transcripts are indicated by individual symbols. **(C)** Representative image of a mature TLS containing two HIV-1 p24^+^ areas. The left panel shows CD8^+^ T cells in orange, and the right panel shows CXCL13 transcript density. **(D)** UMAP plot of T cell subclusters in C5 lymphoid tissue. Cells are colored by annotated T cell subtype (left), HIV status (middle) or localization within the lymphoid tissue (right). **(E)** Distribution of CD8^+^ T cells and Exhausted CD8^+^ T cells within different lymphoid tissue localizations. **(F)** Violinplots showing average expression of indicated T cell markers in CD8^+^ T cells and Exhausted CD8^+^ T cell populations. Statistical significance was tested using Wilcoxon rank-sum test and significance is indicated by *** p < 0.001. **(G)** Magnified view of HIV-1 p24^+^ area 2 analyzed by spatial transcriptomics. In the left panel, cell borders are shown in grey, and *CD8A/CD8B*, *CD3E/CD3G/CD3H*, and *CD4* transcripts are indicated by individual symbols. In the right panel, a T cell overlapping with p24^+^ staining is highlighted (circle), with *CXCL9/CXCL10/CXCL11* transcripts shown in blue and *CXCR3* transcripts in yellow.

HIV-p24^+^ cells within TLS co-localized with follicular CD4^+^ T helper cells within the B cell zone, which contained very limited numbers of CD8^+^ T cells (**Fig. 6B**), pointing to a possible sanctuary role of the TLS in the colon. In immature TLS, CD8^+^ T cells were interspersed among follicular T and B cells (**Fig. 4E**) while in mature TLS with clearly separated T and B cell zones, the majority of CD8^+^ T cells localized outside the B cell zone’s boundaries defined by *CXCL13* expression (**Fig. 6C**, **Fig. 4E**). The CD8^+^ T cells detected within the B cell zone of mature TLS formed a transcriptional cluster markedly distinct from CD8^+^ T cells outside the TLS (**Fig. 6D-E**). This cluster exhibited a gene expression profile consistent with functional exhaustion, characterized by elevated expression of inhibitory receptors (*PD-1, LAG3, HAVCR2*) and reduced expression of stemness-associated markers (*e.g. IL7R*) (**Fig. 6F**). CD8^+^ T cells within immature TLS and those outside of B cell zones clustered closely together and showed no signs of functional exhaustion (**Fig. 6D**), indicating that only the CD8^+^ T cells close to reservoir cells with the B cell zone become chronically activated and functionally inactive. In support of this model, the HIV-p24 signal adjacent to TLS co-localized with CD4^+^ T cells in close proximity to CD8^+^ T cells, indicating that those cells may be appropriately targeted by CD8^+^ T cells. However, HIV-p24 signals overlapped with areas of increased *CCL20* or *CXCL9/CXCL10/CXCL11* expression, suggesting active recruitment of infected CD4^+^ T cells to TLS and eventual migration into segregated B cell zones (**Fig. 6G, Fig. S13**).

Collectively, these findings demonstrate that HIV-infected CD4^+^ T cells preferentially localize within or adjacent to TLS in the HIV^+^ colonic mucosa. TLS-associated B cell zones spatially exclude functional CD8^+^ T cells, likely limiting effective CD8^+^ T cell-mediated clearance of infected cells and thereby creating a protective niche that could facilitate HIV persistence within TLS.

## DISCUSSION

In this study, we used scRNA sequencing and spatial transcriptomics to map the organization of the intestinal immune response in tissue biopsies from two distinct anatomical sites of PWH on ART and HIV-negative participants. Our data identify a perpetual inflammatory loop in both the colon and ileum as well as formation of TLS in the colon. TLS offer a compelling structure physically separating reservoir cells from functional CD8^+^ T cells and shielding them from antiviral attack. These structures are also associated with the remodeling of the stem cell niche in the colon, decreasing the pool of functional stem cells and giving rise to stressed inflammatory crypt cells with dysregulated regenerative signaling. These cells may not properly renew the epithelium during ongoing gut regeneration and contribute to barrier defects, further sustaining chronic immune activation, inflammation, and susceptibility to comorbidities in PWH.

The first feature we identified is the localized accumulation of CD8^+^ T cells across both the ileal and colonic mucosa in PWH. This recruitment was strongly associated with localized hotspots of myeloid cell-derived CXCL9/10/11 expression, regardless of the specific tissue site. CXCL9/10/11 chemokines are known to position CXCR3^+^ effector cells within the mucosa following infection^46^. In our study, these hotspots emerged within the lymphoid tissue of the small intestine (**Fig. 2A**) or within the supepithelial tissue niche and adjacent to TLS in the large intestine in PWH (**Fig. 3K**). In contrast, homeostatic CXCR3 signals were typically restricted to the upper lamina propria or absent in HIV^-^ controls^47^. CXCR3 ligands are induced by IFN-α, IFN-γ and pattern recognition receptor activity, and CD8^+^ T cells are themselves the major source of IFN-γ in the tissue. This points towards a potential pathological feed-forward loop: infiltrating CD8^+^ T cells become locally activated, secreting cytokines, which in turn stimulate local myeloid cells to produce further CXCR3 ligands, thereby driving additional cytotoxic T cell infiltration. In addition, CD8^+^ T cells in both the ileal and colonic mucosa remodel the local signaling network by expressing high levels of *CCL3*, *CCL4* and *CCL5*, likely fueling further recruitment of CCR5^+^ immune cells, including macrophages, neutrophils and lymphocytes and ultimately inflating lymphoid structures in the intestine.

Notably, CXCR3 was shown to be a prevalent marker on both HIV-infected CD4^+^ T cells and HIV-specific CD8^+^ T cells within the intestinal mucosa, suggesting that CXCR3-guided infiltration could facilitate the positioning of both effector and target cells in the same tissue niche^48,49^. However, HIV-specific intestinal CD8^+^ T cells exhibit lower cytotoxic potential as compared to their blood-derived counterparts^50^ and CXCR3^+^ CD8^+^ T cells in the HIV+ intestinal mucosa expressed high levels of GZMK (**Fig. S5D,E**), a marker of a tissue-resident, cytokine-producing CD8^+^ T cell population with low cytotoxic activity that is enriched in inflammatory diseases^51^, suggesting that despite increased numbers of CD8^+^ T cells in the HIV^+^ intestinal mucosa, antiviral cytotoxic activity might still be limited. In general, CXCR3^+^ CD8^+^ T cells are critical for mounting effective antiviral responses in infected tissues^46^. These antiviral effector cells emerge from a population of long-lived, stem-like progenitor cells that continuously generate proliferative intermediates that sustain a local, short-lived effector pool^46^. Aberrant CXCR3-mediated recruitment of activated stem-like progenitor CD8^+^ T cells in inflammatory tissues and continuous exposure to their antigen, however, facilitates their differentiation into short-lived terminal effector cells at the expense of the memory precursor pool and results in functional exhaustion^52,53^, pointing towards the possibility that the chronic inflammatory microenvironment decreases the cytotoxic potential of HIV-specific T cells over time. Importantly, the expansion of those stem-like progenitor CD8^+^ T cells in PWH following ART interruption is strongly associated with post-treatment viral control^54,55^, suggesting that inhibiting the CXCR3 signaling axis could present a promising strategy to improve antiviral CD8^+^ T cell responses and treatment outcome in PWH.

The second notable feature of HIV^+^ mucosal tissues is the formation of TLS in the sigmoid colon (**Fig. 4**). TLS typically develop in response to local antigen stimulation and have been documented in autoimmune diseases, cancer and infections^45^. We attribute the formation of TLS and the presence of multiple TLS developmental stages within individual biopsies to the persistence of HIV-infected cells in the intestinal mucosa, which would provide a source of chronic local antigen exposure. At the moment, the cause of TLS formation and the duration after antigen clearance require further study, but one possibility is that TLS initiate around HIV^+^ reservoir cells and persist after local viral antigen exposure has decreased or simply has become undetectable with the method applied in this study. Previous studies have pointed to infection-associated TLS formation as facilitator of the local immune response and critical for effective pathogen control^34,35,56^. Several observations from our study suggest a distinct role for intestinal TLS in promoting aberrant epithelial regeneration and persistence of the viral reservoir in the context of treated HIV infection.

First, TLS were associated with the emergence of a distinct TLS-adjacent epithelial crypt cell population characterized by markers of inflammatory regeneration (**Fig. 5A-C**). Our data further suggests that TGFB1 produced by B cells within adjacent TLS may contribute to the induction of these “inflammatory crypt cells”^43,57^, which exhibited gene expression indicative of increased Wnt signaling through overexpression of the FZD7 receptor (**Fig. 5D-E**). This observation is of particular interest given that elevated FZD7 expression has been reported across multiple cancers and is thought to contribute to dysregulated Wnt signaling, a central pathway in tumorigenesis^58^. Recent studies suggest FZD7 promotes early cancer stem cell expansion, potentially facilitating neoplastic initiation^59–61^. In this context, TLS-associated FZD7 upregulation in the colonic mucosa of PWH on ART may provide a mechanistic link between persistent intestinal inflammation and the increased prevalence of intestinal neoplastic transformation and colorectal cancer reported in the HIV-positive population^62,63^ .

Second, the TLS microenvironment harbored all the HIV-p24^+^ cells we detected in our analyses, suggesting that TLS may function as protective niches for persistent HIV infection. HIV-infected CD4^+^ follicular T cells can theoretically become incorporated into developing structures, as markers of HIV-infected rectal CD4^+^ T cells strongly overlapped with those of TLS-resident lymphocytes (**Fig. 6B, Fig. S13**)^30^. A similar protection of transcriptionally active, infected cells from CD8^+^ T cell-mediated clearance has previously been described for transcriptionally active, infected cells in B cell follicles of lymph nodes^64^, analogous to HIV-p24^+^ cells within the center of mature TLS observed here, and further supports a reservoir-protective role for TLS. The persistence of transcriptionally active HIV proviruses is specifically noteworthy as only they can spontaneously produce p24 antigen used for detection in this study and are the source of viral rebound following treatment interruption^65^. In a SIV model, 96% of early rebounding viremia following treatment interruption originates from the gastrointestinal tract^66^, suggesting that the intestinal tract may represent a preferential niche for the persistence of transcriptionally active reservoirs and thereby present a crucial challenge to HIV cure.

Together our findings that epithelial regeneration is disrupted, inflammatory signaling is on a self-sustaining loop and functional CD8^+^ T cells are spatially separated from infected CD4^+^ T cells by TLS in the intestinal mucosa of PWH on long-term ART provide a framework for future therapeutic strategies aimed at restoring gut integrity, breaking inflammatory circuits and eliminating tissue-based HIV persistence.

## METHODS

### Participants and tissue collection

The study complies with the ethical regulations as approved under the University of California at San Francisco institutional review board (IRB#: 10-01218 & 11-07551). Informed consent was obtained from all study participants.

PWH on ART and HIV-negative study participants were recruited and consented at San Francisco General Hospital for gastrointestinal tissue sampling for research purposes. The study participants were invited from the SCOPE cohort, which is an ongoing longitudinal study of over 1500 PLWH and uninfected adults based at San Francisco General Hospital; additional study participants were patients scheduled for colonoscopy procedures and were invited to participate in the study. Clinical information of the study participants are summarized in **Supplementary Table 1**.

Prior to their colonoscopy procedure, study participants completed a split-dose laxative bowel preparation and underwent a blood draw. Routine colonoscopy procedure and examination was performed to the cecum with the intent to intubate the ileocecal valve and access the terminal ileum. Ileal biopsies were obtained followed by rectosigmoid biopsies which were obtained between 10 and 30 cm from the anus using jumbo forceps. Several biopsies were formalin-fixed and paraffin-embedded (FFPE) for spatial transcriptomics analysis of dissociated and other biopsies fixed following the 10x Genomics Flex instructions for scRNA sequencing analysis.

### Chromium Fixed RNA single cell RNA sequencing

Single-cell RNA sequencing of biopsy material was performed using the 10x Genomics Chromium Flex platform according to the manufacturer’s instructions, with the Chromium Controller, Chromium Fixed RNA Human Transcriptome Kit (1000900), and GEM-X/Chip Q Single Cell Kit. Briefly, following biopsy collection, tissues were weighed, minced, and fixed in Fixation Buffer for 18 hours at 4°C, then stored at −80°C until further processing. Once multiple samples had been collected, they were thawed and processed in batches. Tissues were further dissociated using gentleMACS C Tubes and the Octo Dissociator (both from Miltenyi Biotec) to generate single-cell suspensions. Cell suspensions were counted and subjected to probe hybridization, after which samples were pooled for downstream GEM generation, library preparation, and sequencing. Libraries were quantified and quality-controlled using the Agilent Bioanalyzer High Sensitivity DNA Kit. Sequencing was performed on Illumina NovaSeq X and NovaSeq 6000 S4 instruments using 100-cycle runs.

### Single cell sequencing analysis

Raw sequencing data were preprocessed with CellBender (version 0.3.2) to remove background reads and then aligned and demultiplexed using Cell Ranger (version 7.0.0; 10x Genomics) for barcode processing, UMI counting, and gene expression quantification. Filtered count matrices were subsequently analyzed in Seurat (v. 5.1.0). Cells with more than 300 UMI counts and less than 20% mitochondrial UMI counts were retained for downstream analysis.

Cells derived from the ileum and sigmoid colon across different samples were integrated into a single Seurat object each using fastMNN. For visualization, a uniform manifold approximation and projection (UMAP) embedding was used within Seurat. Cell identities were assigned based on the expression of established marker genes.

Absolute differences in cell type frequencies between HIV+ and control samples were assessed using an unpaired t-test (see **Supplementary Table 5, 7** for raw data). For T cell subcluster analysis, all annotated T cell clusters were subset using Seurat’s Subset function and processed as described above. For differential expression analysis, original UMI counts were aggregated by summation across cells within each cell type to generate pseudobulk profiles using Seurat’s AggregateExpression function. Differential expression testing was then performed separately for each cell type using DESeq2 (version 1.50.2). Ranked gene lists were used for gene set enrichment analysis (GSEA) with the fgsea package (version 1.34.2), using Hallmark gene sets from the Molecular Signatures Database (MSigDB). Pathways with an adjusted P value < 0.05 were considered significantly enriched, and the 10 most significant pathways for each tissue site were selected for display.

### 10x Xenium Spatial Transcriptomics

#### Gene Panel Design

Xenium in situ technology (10x Genomics) utilizes predefined gene panels composed of padlock probes targeting specific mRNA transcripts. Each padlock probe contains two complementary sequences that hybridize adjacently on the target transcript, along with a gene-specific barcode. Upon successful hybridization, probe pairs are ligated to form a circular molecule, which is subsequently amplified via rolling circle amplification to enhance signal detection and improve signal-to-noise ratio during decoding. A total of 422 genes were included in this study, comprising 322 genes from the Xenium Human Colon Gene Expression Panel (1000642) and 100 genes from a custom-designed panel (all genes are shown in **Supplementary Table 4**). The custom gene set was curated based on prior single-cell RNA-seq data, prioritizing genes differentially expressed between HIV-positive and control samples, as well as genes associated with immune cell phenotypes and epithelial stress responses.

#### Xenium sample preparation

All reagents, including water, were molecular-grade and nuclease-free. FFPE tissue blocks were sectioned on a microtome (Leica RM2245), and sections (5 µm) were mounted onto Xenium slides (10x Genomics, 1000460). After drying, the tissue slides were baked at 42°C for three hours, deparaffinized, and subsequently placed into imaging cassettes for downstream processing. In brief, decrosslinking was performed to enable access to subcellular RNA targets, followed by gene-specific probe hybridization overnight (18 h at 50 °C). After washes to remove unbound probes, bound probe pairs were ligated (2 h at 37 °C) and amplified via rolling circle amplification (2 h at 30 °C). Slides were processed with the Xenium Cell Segmentation Kit (10x Genomics, 1000662) according to the manufacturer’s protocol. Prepared slides were stored in PBS-T at 4 °C in the dark until imaging on the Xenium Analyzer.

#### Xenium Analyzer run

The Xenium Analyzer (10x Genomics Xenium Analyzer) is an automated platform for high-resolution spatial transcriptomics that enables subcellular localization of RNA targets. Regions of interest were selected by manually annotating sample areas on an initial low-resolution whole-slide image. Following loading of reagents for two slides, all experimental steps were performed automatically by the instrument’s integrated fluidics and imaging system. Built-in analysis pipelines generated quality scores for each detected transcript based on confidence in signal detection and decoding. Data acquisition and processing were performed using instrument software version 4.0.1 and Xenium Ranger version 4.0.0.

#### Post-Xenium immunohistochemistry

Following imaging, slides were removed from the Xenium Analyzer and immediately processed for immunohistochemical staining of the HIV-1 p24 capsid antigen and counterstained with hematoxylin. In brief, quenching was performed according to the 10x Genomics protocol CG000613, followed by blocking of endogenous peroxidase activity using 3% H₂O₂ for 10 minutes at room temperature (RT). After washes in water and TBS with 0.1% Tween-20 (TBS-T), samples were blocked with 5% goat serum in TBS-T for 1 hour at RT and incubated overnight at 4°C with primary antibody (anti-HIV-1 p24, 1:200 dilution, Abcam ab63958) prepared in SignalStain antibody dilution buffer (Cell Signaling Technology, #8112L).

After washing in TBS-T, slides were incubated with an anti-mouse secondary antibody (Fisher Scientific, #31430, 1:500 dilution) for 1 hour at RT, followed by additional washes. Signal detection was performed using DAB substrate (Cell Signaling Technology, #8059S) for 7 minutes at RT. Slides were then rinsed in water, counterstained with hematoxylin for 1 minute (Sigma, #MHS16), and washed in tap water until clear. Dehydration was carried out through graded ethanol washes (50%, 70%, 90%, and 100%) followed by xylene clearing. Slides were mounted and allowed to dry overnight at RT. Histological images were acquired using a Leica Aperio Versa Slide Scanner.

#### Spatial transcriptomics data processing

Using the Xenium Onboard Analysis pipeline, cell segmentation was performed based on the cell segmentation staining, which combines membrane, cytoplasmic, and ribosomal RNA interior labeling along with nuclear DAPI staining. The resulting segmentation masks were used as priors for Baysor (version 0.7.1; https://github.com/kharchenkolab/Baysor, prior_segmentation_confidence=0.8) implemented via the SOPA package (version 2.1.11, https://github.com/gustaveroussy/sopa) to further refine cell boundaries.

#### Dimensionality reduction, clustering and cell type annotation

Using Scanpy (v 1.11.3, https://github.com/scverse/scanpy), single-sample AnnData objects were concatenated into a unified AnnData object. Cells with less than 10 detected genes and less than 50 transcripts were removed. For batch correction and generation of a latent embedding, a variational autoencoder framework was applied using scvitools (version 1.3.2, https://github.com/scverse/scvi-tools): The scVI model (n_latent=30, n_layers=2, gene_likelihood=”nb”) was trained on raw counts with sample ID as a batch covariate, and scANVI was initialized from the trained scVI model using cluster annotations as labels.

The integrated AnnData object was then imported into Seurat for downstream processing. Seurat objects were first split by tissue type and then SCTransform was used for normalization followed by standard dimensionality reduction and clustering using Seurat v.5.1.0. Initial Seurat clusters were annotated to high-level cell types based on marker genes assessed using the Seurat v5’s FindMarkers function, including *BMP5* and *TIMP3* (stromal), *EPCAM* (epithelial), *PTPRC* (immune). New Seurat objects were created for each of the three lineages, and dimensionality reduction and clustering were performed again as described above. Clusters were then given first-pass cell-type labels based on marker genes identified by the FindMarker function. As lineage and subgroup splitting became more accurate, clusters were relabeled with revised annotations. ‘Stray’ clusters that did not belong to the lineage or sublineage they were originally assigned to, as well as clusters that were marked by genes from more than one lineage, received final annotations based on shared marker genes and spatial patterns with confidently labeled clusters. For ileal tissues, this resulted in 25 final cell types, including 3 stromal, 10 epithelial, and 12 immune. For sigmoid colon tissues, this resulted in 27 final cell types, including 5 stromal, 11 epithelial, and 12 immune.

#### Computational niche identification

Spatial neighborhoods were identified with CellCharter (version 0.3.2, https://github.com/CSOgroup/cellcharter), using a spatial connectivity graph generated with Squidpy (version 1.6.1, https://github.com/scverse/squidpy) together with latent gene embeddings derived from scANVI. Based on cluster stability analysis, k = 9 was selected as the optimal number of clusters and used for downstream analyses. Differential gene expression analysis between HIV+ and HIV- control tissue niches was performed using the Seurat and edgeR frameworks. Spatial transcript counts from the Seurat object were aggregated into pseudobulk profiles by grouping cells according to HIV status, sample identifier, and CellCharter-defined tissue niches. For each tissue niche, differential expression between HIV-positive and HIV-negative groups was conducted independently. Genes were pre-filtered to retain those with a minimum count of five in at least one group. Differential expression testing was performed using quasi-likelihood F-tests, and all genes were retained without ranking-based filtering.

#### Spatial Cell-Cell Communication Analysis

Spatial cell-cell communication analysis was performed using SpatialCellChat (version 3; https://github.com/jinworks/CellChat) following published guidelines ^67^. Briefly, ROIs were annotated by mapping external metadata to the Seurat object, and cells were subset by sample and ROI to generate region-specific datasets. Spatial coordinates and normalized SCT assay data were used to construct CellChat objects grouped by cell type. A curated human ligand–receptor database (CellChatDB) was used, with the addition of the WNT2B–FZD7 interaction based on prior experimental evidence ^42^. Genes were filtered and spatially variable, overexpressed features were identified using the “meringue” method, followed by inference of ligand-receptor interactions. Communication probabilities were computed using a 250 μm interaction range, and network centrality metrics were calculated to assess cell-type importance. To further characterize signaling structure, outgoing and incoming communication patterns were decomposed into topics, representing shared signaling programs across cell types, which were visualized spatially and summarized by cell-type contributions and associated pathways.

#### CXCR3 ligand hotspot analysis

We defined CXCR3 ligand hotspots (containing CXCL9, CXCL10, and CXCL11) as regions containing >15 transcripts within a 10 × 10 µm area. These regions were expanded to generate ROIs by including a surrounding margin of 10 × 10 µm. For each hotspot ROI, a spatially matched negative control ROI was defined from adjacent tissue lacking elevated CXCR3 ligand expression. Differential gene expression within hotspots was assessed using paired t-tests comparing average gene expression in each hotspot ROI to its corresponding matched control ROI.

#### Statistical analysis

If not otherwise indicated, statistical testing was performed in GraphPad Prism (version 11.0.0) using tests and conditions described in respective figure legends.

## Data availability

scRNAseq and spatial transcriptomics data will be deposited to the Gene Expression Omnibus database before publication. Code that was used to generate, analyze and visualize data can be accessed here: https://github.com/juliaprigann-dotcom/HIV-gut

## END NOTES

## Acknowledgements

We gratefully acknowledge support from the P. and E. Taft Foundation, Gladstone Institutes, the James B. Pendleton Charitable Trust, and the Gordon and Betty Moore Foundation as well as all participants of the study.

## Author contributions

Conceptualization/Methology: J.P.; M.O.; Investigation: J.P., D.B., A.D., A.R., L.G., A.N.; Software/formal analysis/visualization: J.P., D.B., A.D., A.R.; Resources: A.R, M.S.; Supervision: K.P., N.R.R., O.D.K., M.S., M.O.; Funding: O.D.K., M.S., M.O.; Original draft writing: J.P., M.O.; All authors reviewed the final manuscript

## Additional Information

Supplementary Information is available for this paper. Correspondence and requests for materials should be addressed to Melanie Ott.

