## Supplementary Figures for "Spatial sequestration of HIV reservoir cells from CD8^+^ T cells fueled by self-sustained immune circuitry and tertiary lymphoid structure formation in the colon of people with HIV"

### Supplementary Figure 1

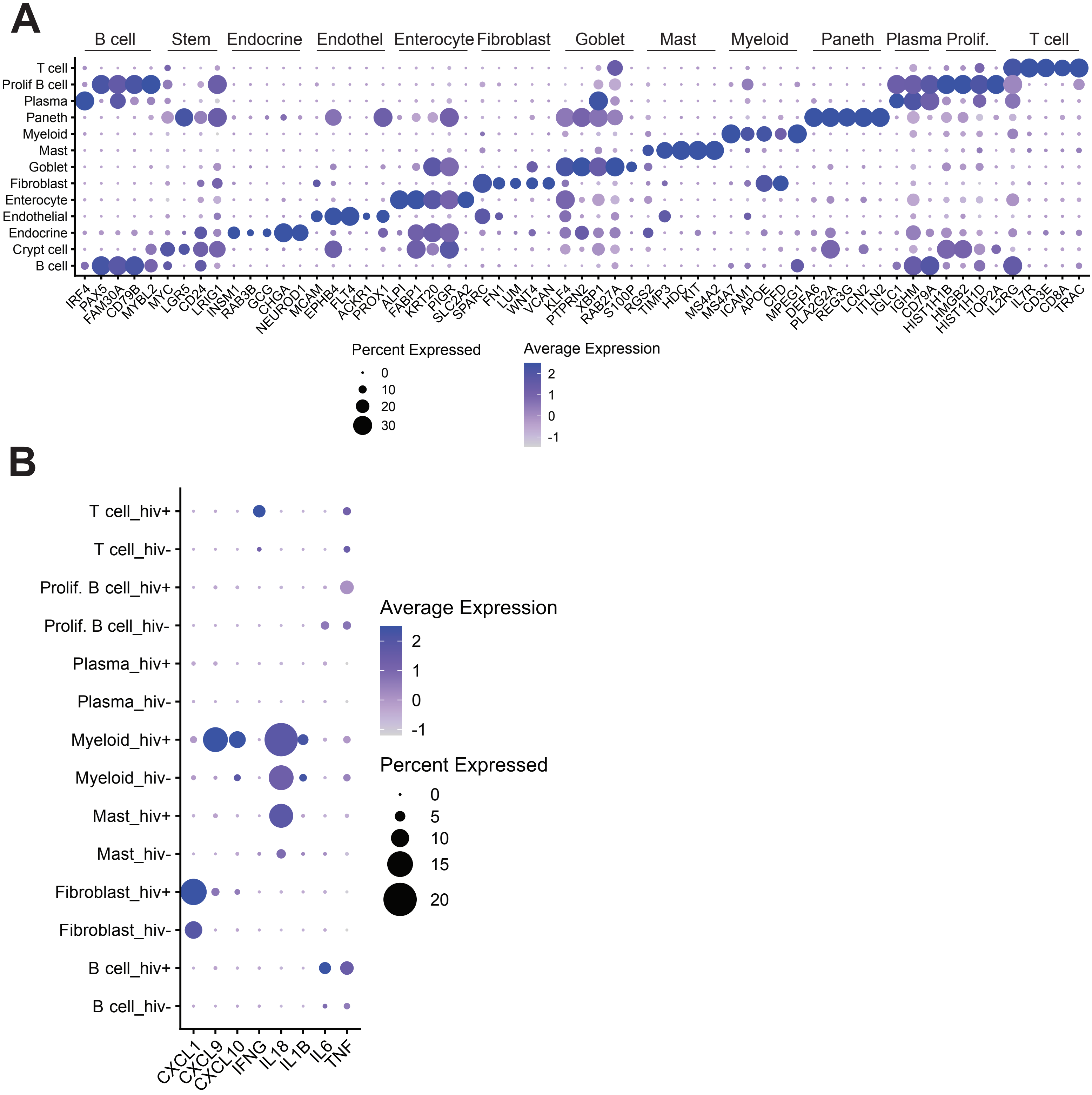

**Supplementary Figure 1. scRNA sequencing analysis of HIV+ and control ileum samples**

**A.** Dotplot showing expression of selected marker genes of individual cell types. The dot size indicates percent of cells expressing the gene and the dot color represents average expression level.

**B.** Dotplot showing expression of selected chemokines and cytokines in immune cells split by HIV status. The dot size indicates percent of cells expressing the gene and the dot color represents average expression level.

### Supplementary Figure 2

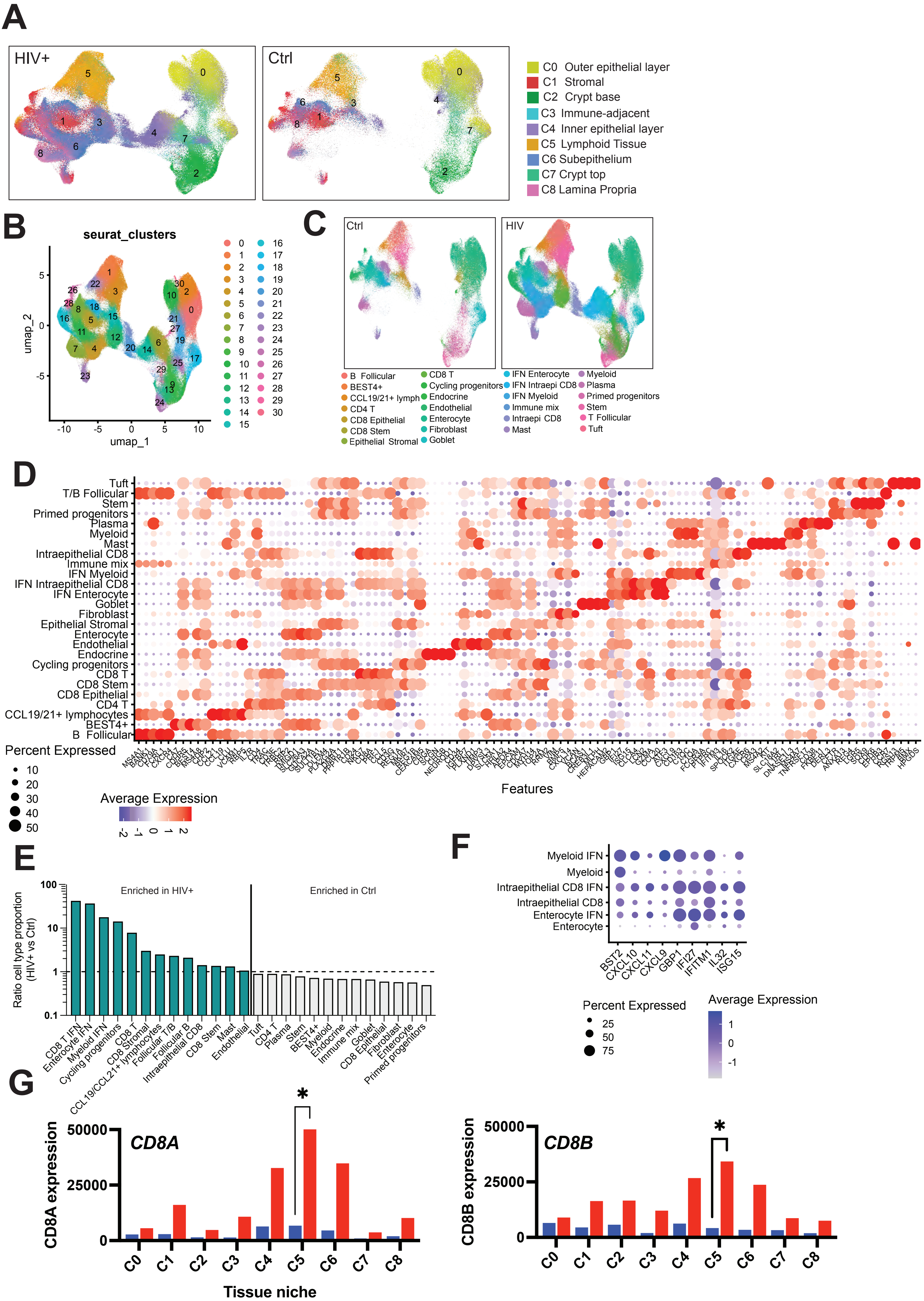

**Supplementary Figure 2. Spatial analysis of HIV+ and control ileum samples.**

**A.** UMAP plot of single cells identified from HIV+ and Control samples by 10x Xenium-based spatial transcriptomics analysis. The color indicates the tissue niche 0-8 identified by CellCharter analysis.

**B.** UMAP plot showing a total of 31 seurat clusters identified from spatial transcriptomics datasets.

**C.** UMAP plot showing cell type annotations in control and HIV+ samples.

**D.** Dotplot showing selected marker gene expression of annotated cell types. The dot size indicates percent of cells expressing the gene and the dot color represents average expression level.

**E.** Ratio of cell type proportion in HIV+ vs control samples. Cell types enriched in HIV+ samples are colored in green, cell types enriched in control samples are colored in grey.

**F.** Dotplot showing marker gene expression of IFN cell types compared to their non-activated counterparts. The dot size indicates percent of cells expressing the gene and the dot color represents average expression level.

**G.** Average expression of *CD8A* and *CD8B* in individual tissue niches of HIV+ and control samples. Statistical significance indicated by * $p < 0.05$ using unpaired t-testing.

### Supplementary Figure 3

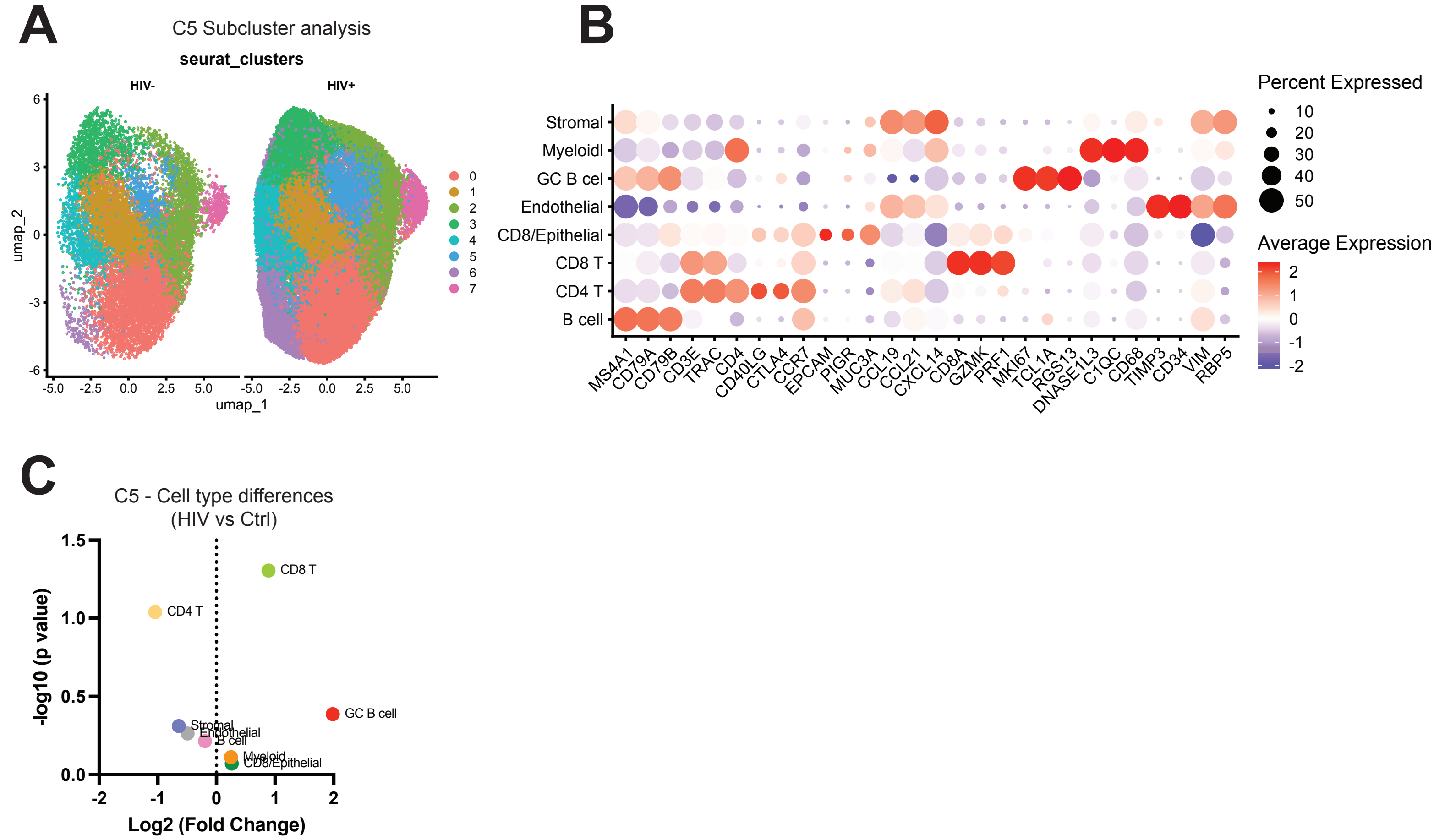

**Supplementary Figure 3. Lymphoid tissue subcluster analysis.**

**A.** UMAP plot showing seurat clusters identified in lymphoid tissue (C5) following subcluster analysis, split by HIV status.

**B.** Dotplot showing marker gene expression of cell types annotated following lymphoid tissue subcluster analysis. The dot size indicates percent of cells expressing the gene and the dot color represents average expression level.

**C.** Differential cell type abundance in HIV+ and Control lymphoid tissues. Shown is the log2 fold change of relative proportion of each cell type and the -Log10 (p value).

### Supplementary Figure 4

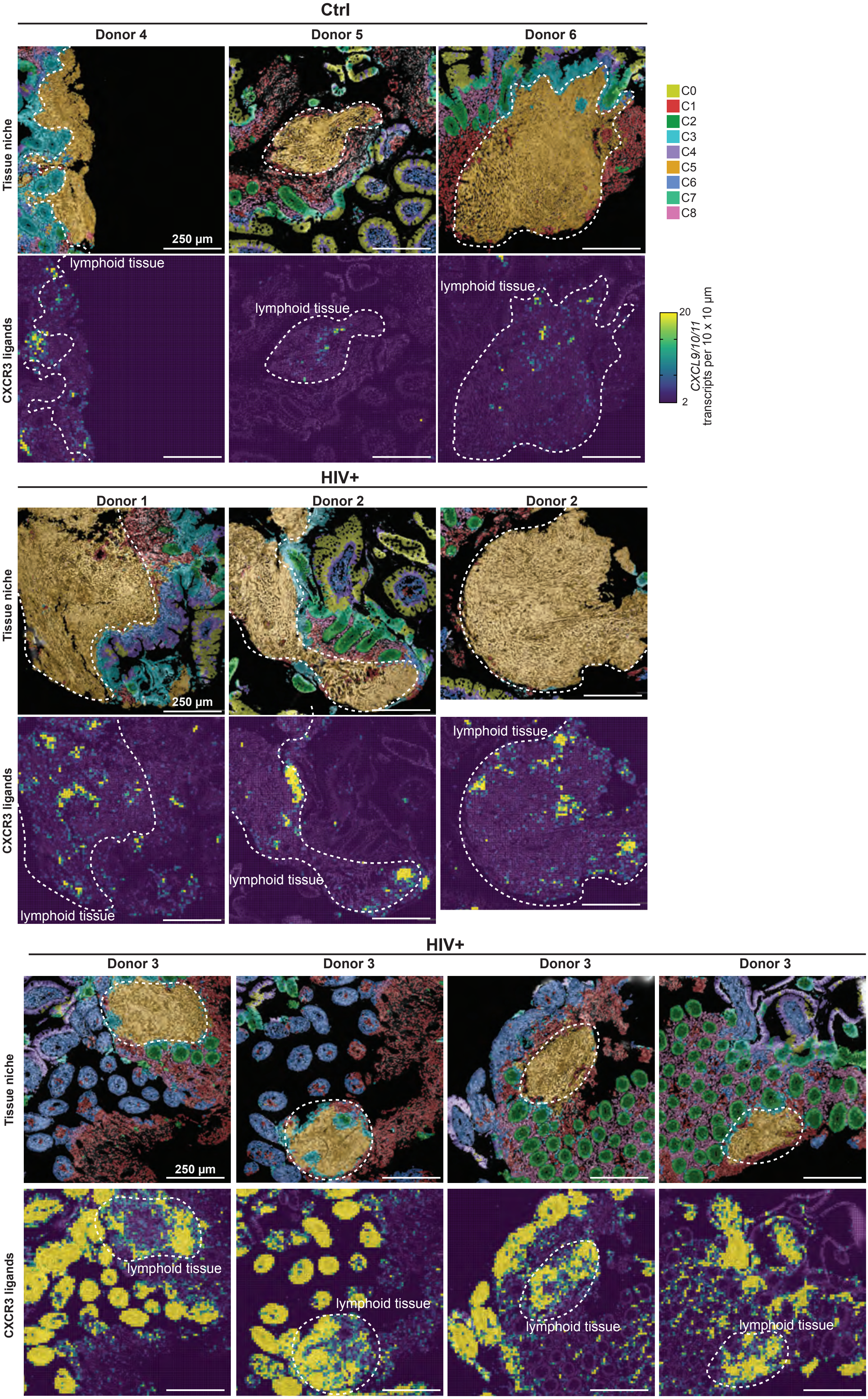

**Supplementary Figure 4. CXCR3 ligand expression analysis.**
Representative images of lymphoid tissue and adjacent tissue niches and density of CXCR3 ligands (CXCL9, CXCL10, CXCL11) within multiple regions of Control and HIV+ samples.

### Supplementary Figure 5

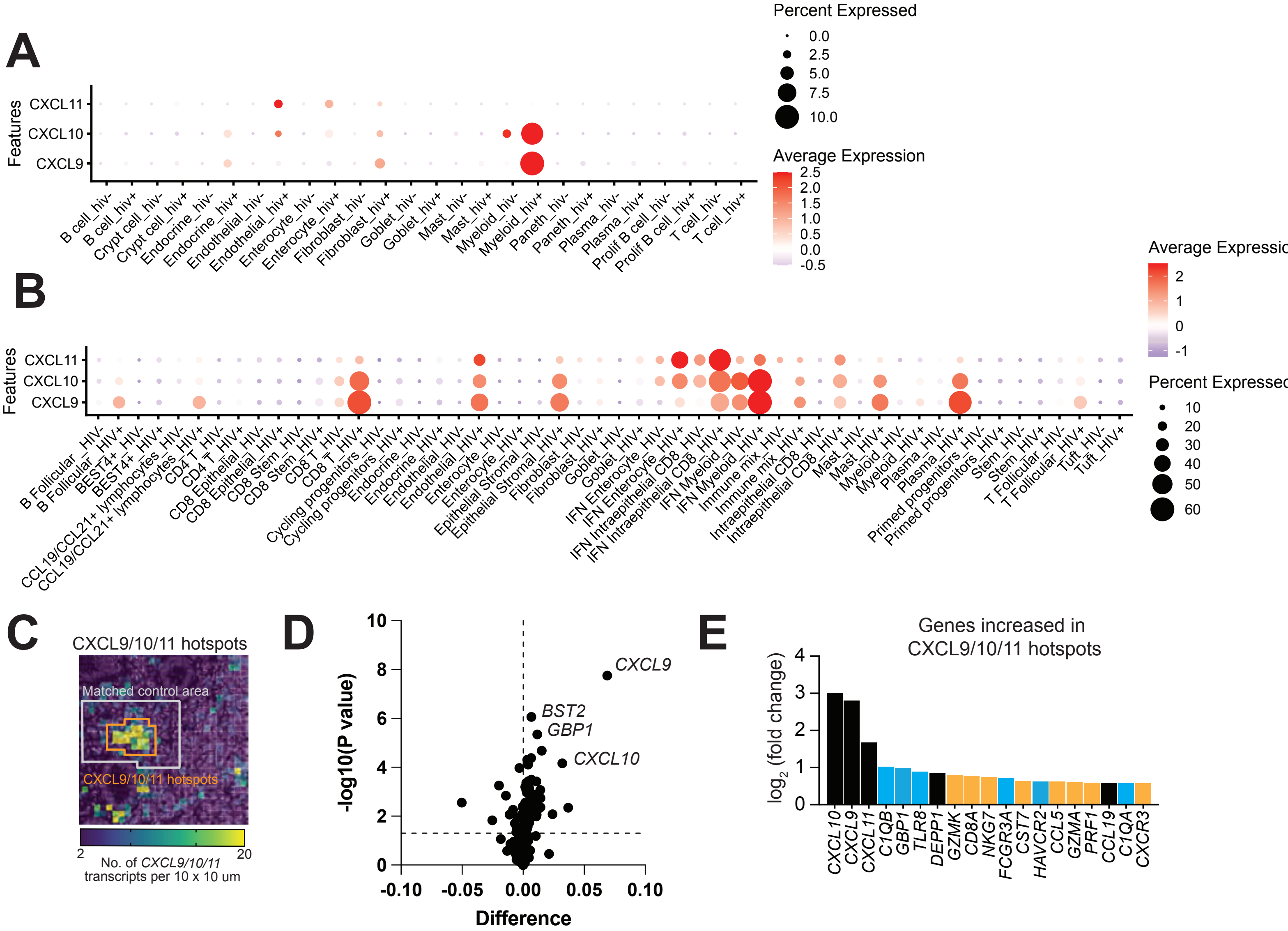

**Supplementary Figure 5. CXCR3 ligand expression analysis.**

**A.** Dotplot showing CXCL9, CXCL10 and CXCL11 expression in individual cell types split by HIV status in scRNAseq analysis. The dot size indicates percent of cells expressing the gene and the dot color represents average expression level.

**B.** Dotplot showing CXCL9, CXCL10 and CXCL11 expression in individual cell types split by HIV status in spatial transcriptomics analysis. The dot size indicates percent of cells expressing the gene and the dot color represents average expression level.

**C.** Representative image of annotation of CXCL9/10/11 hotspots and matched control areas for differential gene expression analysis.

**D.** Volcano plot showing results of the differential expression analysis of CXCL9/10/11 hotspot compared to adjacent areas.

**E.** Results of differential gene expression analysis comparing CXCL9/10/11 hotspots and matches adjacent areas using multiple paired Wilcoxon tests. Shown are the genes increased in hotspot areas with p value $< 0.05$.

### Supplementary Figure 6

**A**

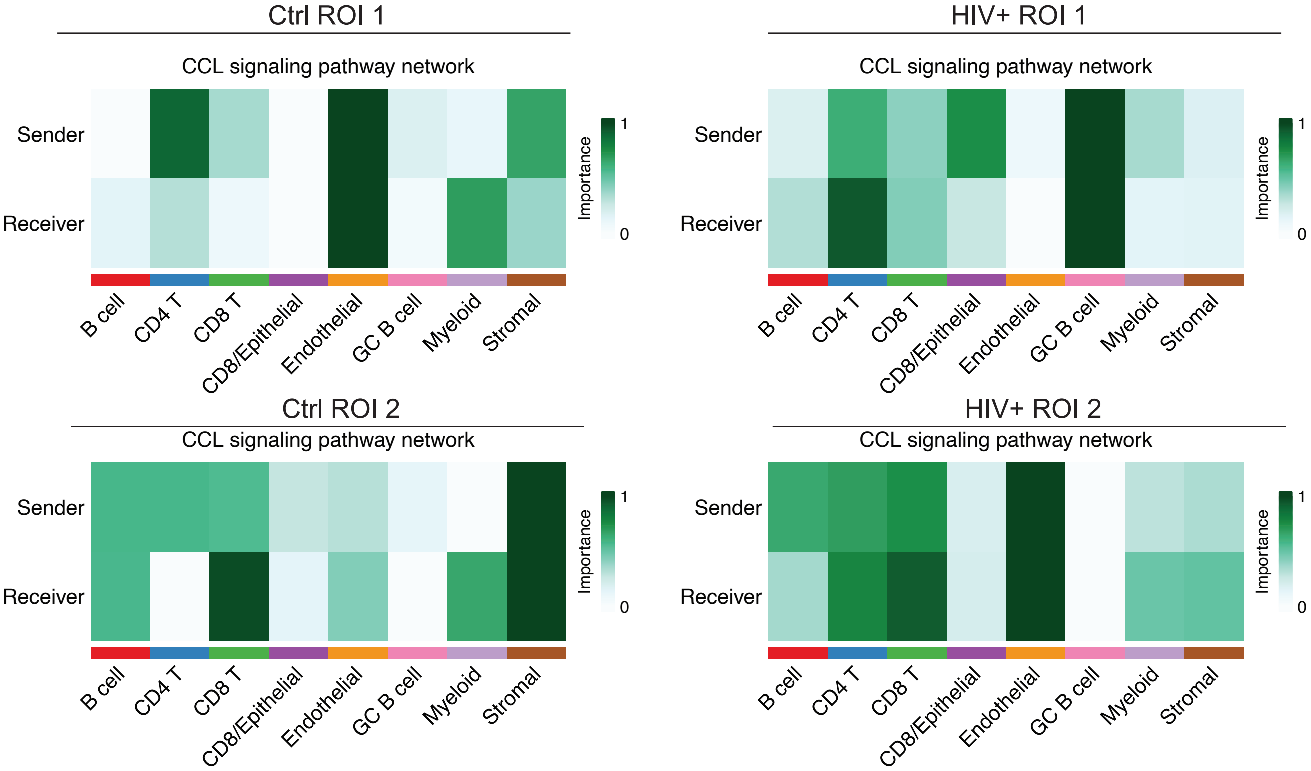


**B**

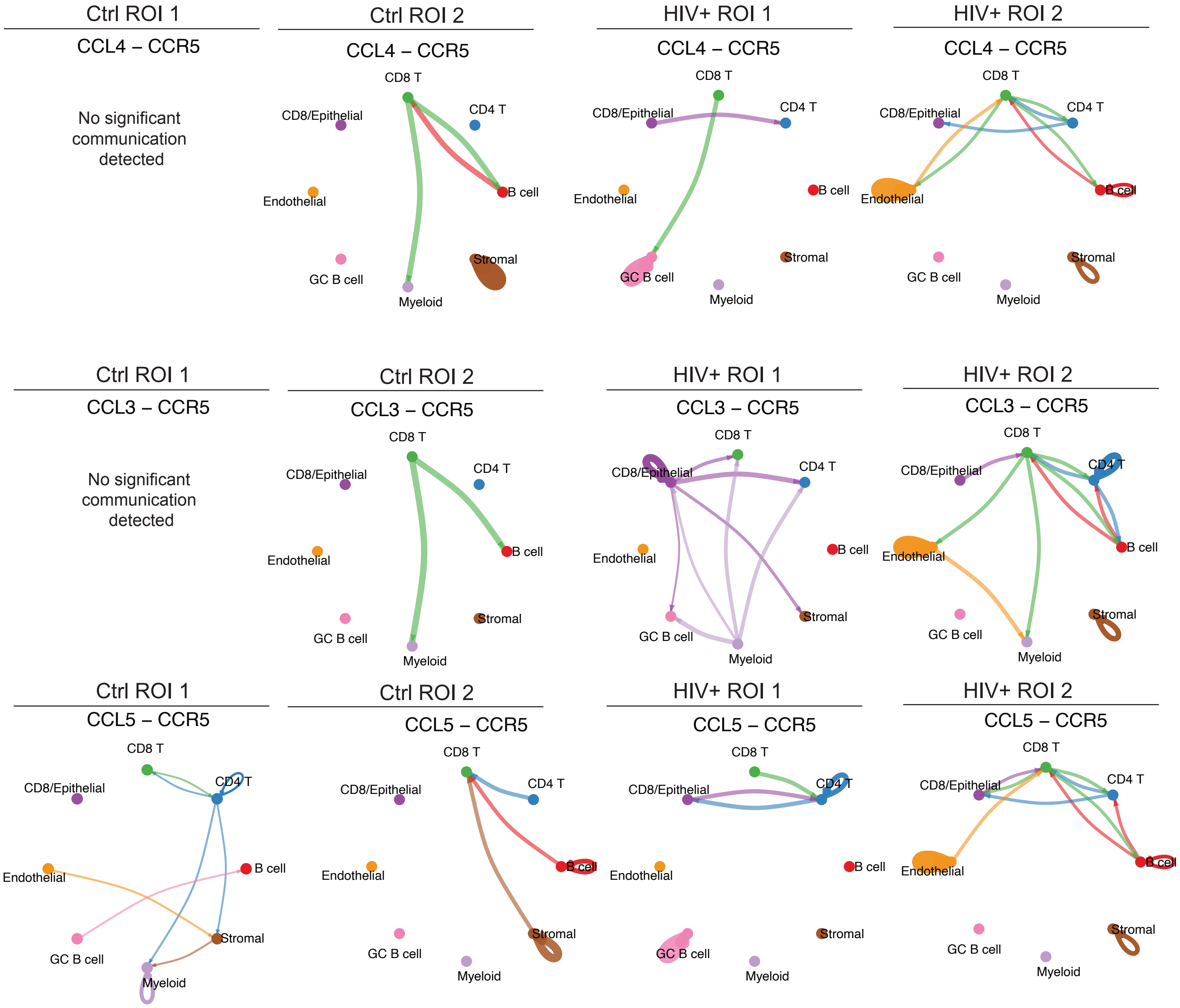

**Supplementary Figure 6. Spatially-resolved cell-cell communication analysis in ileal lymphoid tissues in HIV+ and control biopsies.**

SpatialChat analysis of cell-cell communication within ileal lymphoid tissues for two independent ROIs from distinct control and HIV+ samples were analyzed.

**A.** Heatmaps showing importance of individual cell types within each ROIs in CCL signaling, divided by receiver and sender.

**B.** Circle plots showing signaling networks for indicated receptor-ligand pairs in each ROI with the color of the line corresponding to the sending cell type and the thickness of the line indicating signaling strength.

### Supplementary Figure 7

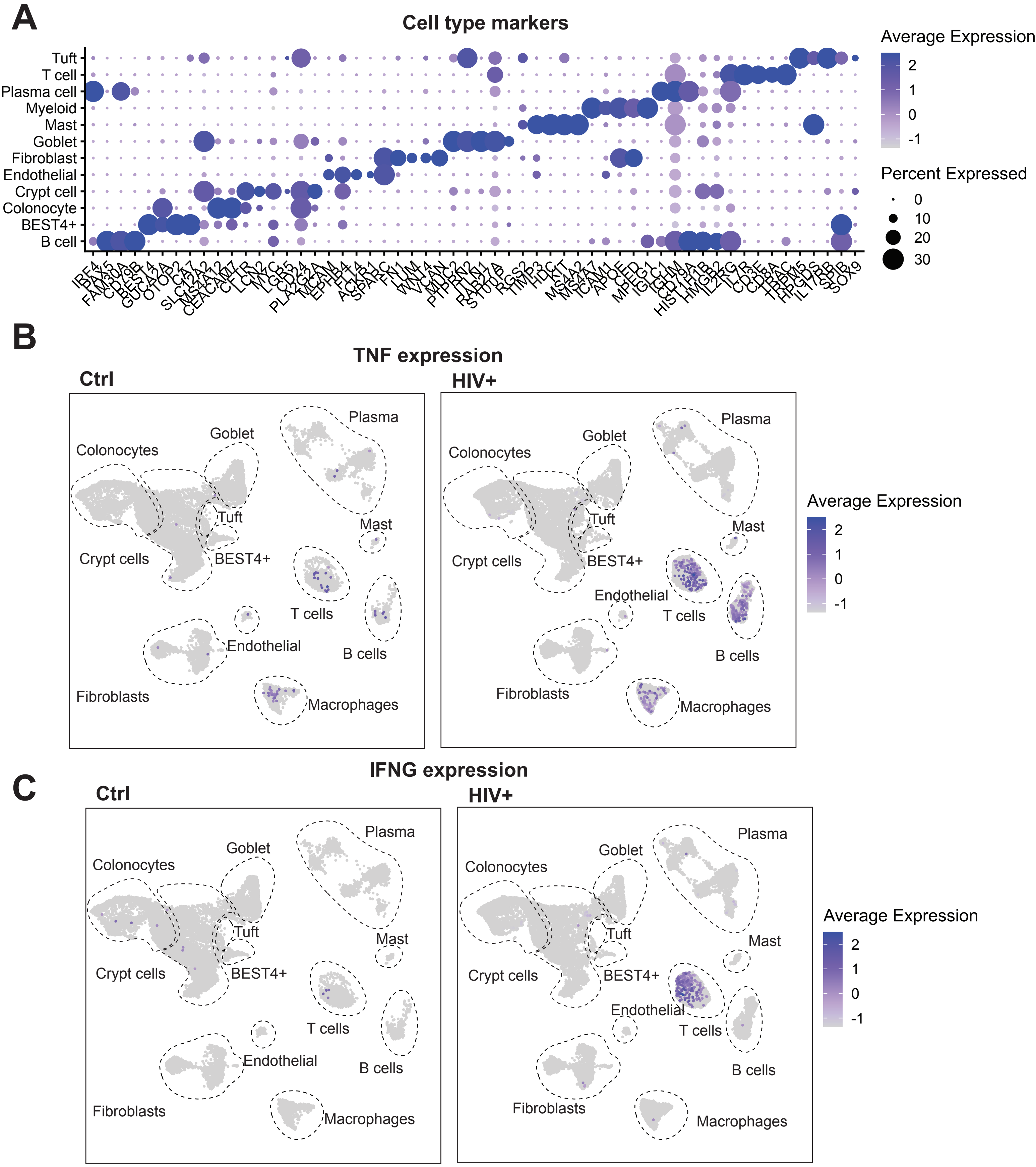

**Supplementary Figure 7. scRNAsequencing data of sigmoid colon biopsies.**

**A.** Dotplot showing selected cell type marker gene expression in individual cell types of scRNAseq analysis. The dot size indicates percent of cells expressing the gene and the dot color represents average expression level.

**B.** UMAP plot showing TNF average expression per cell split by $HIV^+$ and control samples.

**C.** UMAP plot showing IFNG average expression per cell split by $HIV^+$ and control samples.

### Supplementary Figure 8

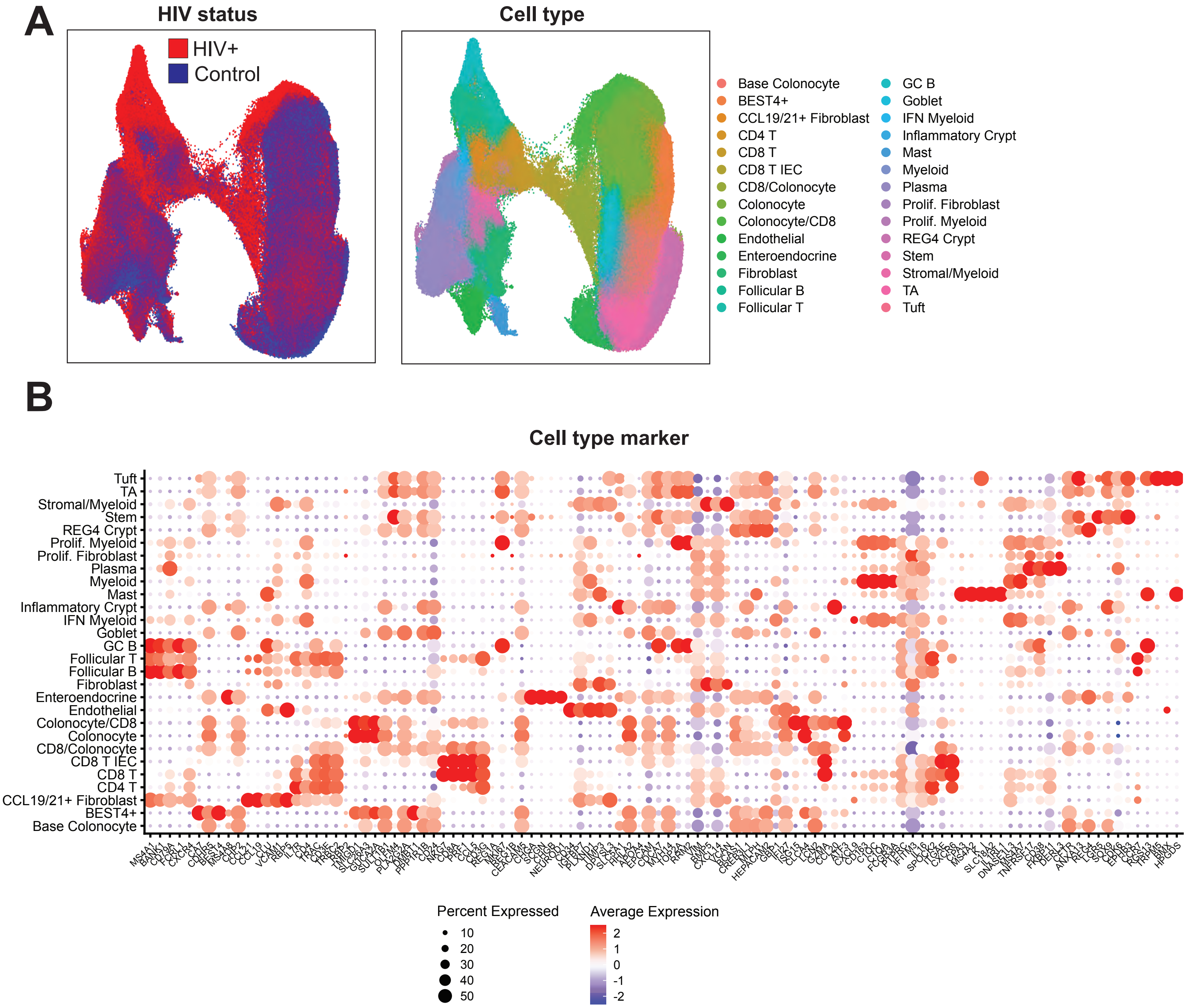

**Supplementary Figure 8. Cell type annotations in spatial transcriptomics data from sigmoid colon biopsies.**

**A.** UMAP plots coloring cells based on their HIV status or cell type annotation.

**B.** Dotplot showing selected marker gene expression of annotated cell types. The dot size indicates percent of cells expressing the gene and the dot color represents average expression level.

### Supplementary Figure 9

**A**

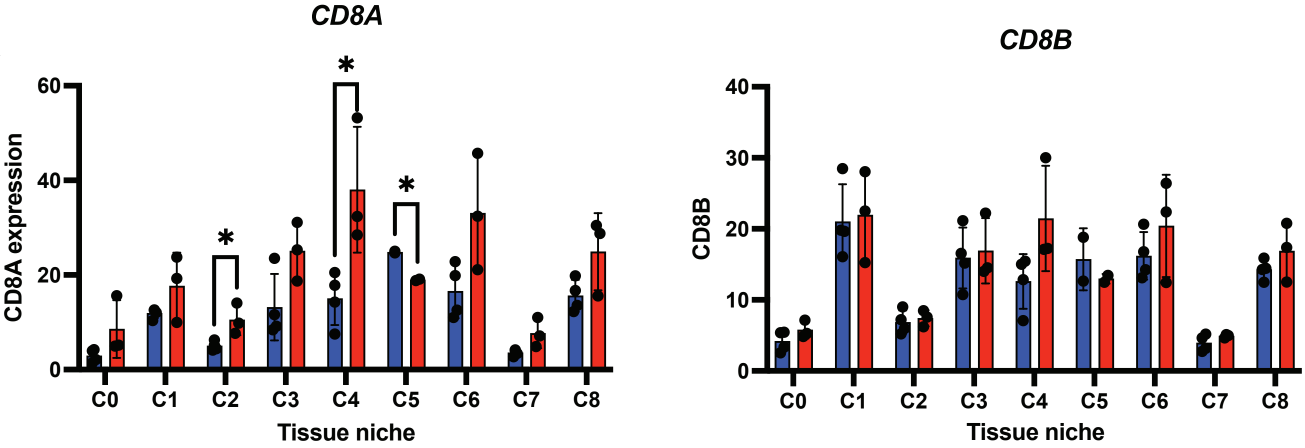


**B**

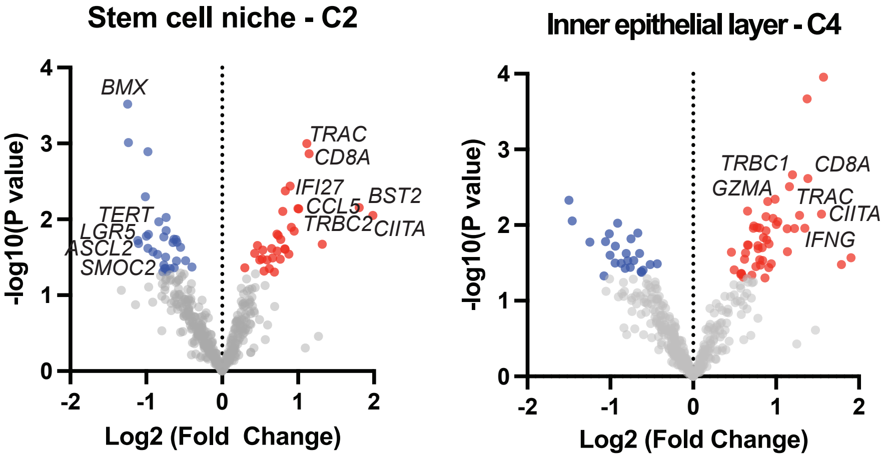

**Supplementary Figure 9. CD8 T cell marker gene expression in sigmoid colon tissue niches**

**A.** Average *CD8A* and *CD8B* expression in tissue niches of the sigmoid colon. Statistical significance indicated by * $p < 0.05$ using unpaired t-testing.

**B.** Violin plots showing differentially expressed genes in the C2 (stem cell niche) and C4 (inner epithelial layer) comparing HIV+ and control samples. Differences reaching statistical significance as defined by p value $< 0.05$ and fold change $> 1.5$.

### Supplementary Figure 10

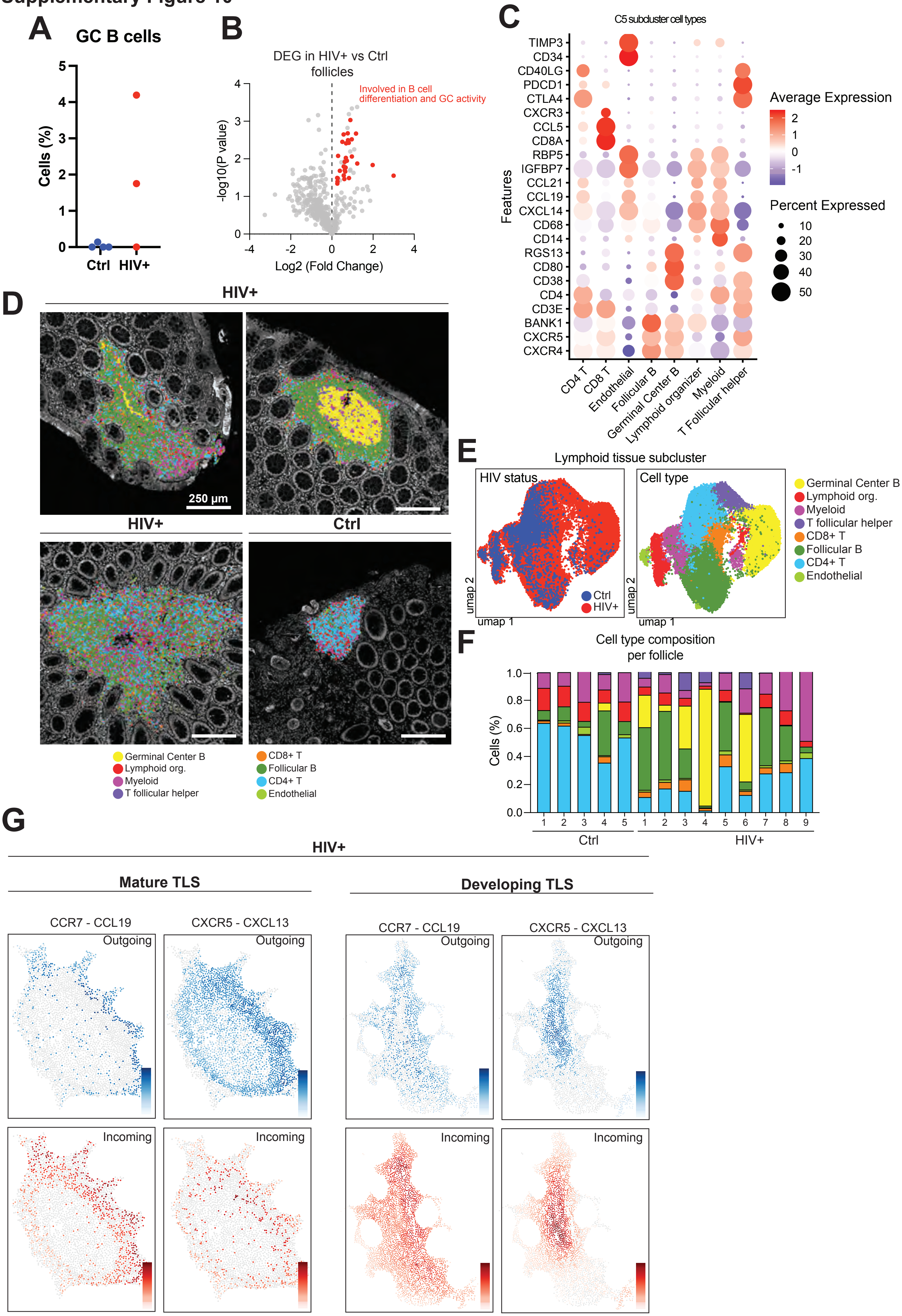

**Supplementary Figure 10. Features of lymphoid aggregates in HIV+ and control biopsies**

**A.** Percent of GC B cells per sample.

**B.** Differential gene expression analysis comparing HIV+ and control lymphoid aggregates using a pseudobulk approach. Shown are the Log2(fold change) and -log10 (p value) for individual genes. Colored in red are all genes significantly upregulated in HIV+ aggregates as defined by a p value $< 0.05$ and fold change $> 1.5$.

**C.** Dotplot showing marker gene expression of cell types identified following lymphoid tissue C5 subcluster analysis. The dot size indicates percent of cells expressing the gene and the dot color represents average expression level.

**D.** Representative images of lymphoid aggregates in HIV+ and control samples. Cells are colored by cell type annotations.

**E.** UMAP plot of C5 subcluster analysis with cells colored by HIV status (left) and cell type annotation (right).

**F.** Cell type composition of individual lymphoid follicles observed in HIV+ and control aggregates.

**G.** SpatialCellChat analysis of a mature and developing TLS. Shown are the spatial distributions of the significantly expressed CCR7 - CCL19 and CXCR5 - CXCL13 signaling pathways.

### Supplementary Figure 11

**A**

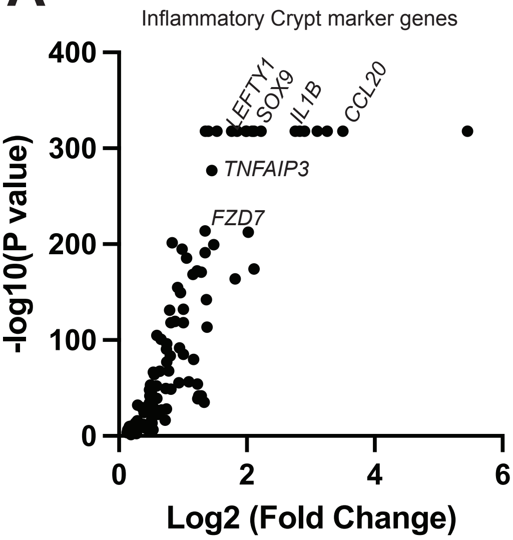


**B**

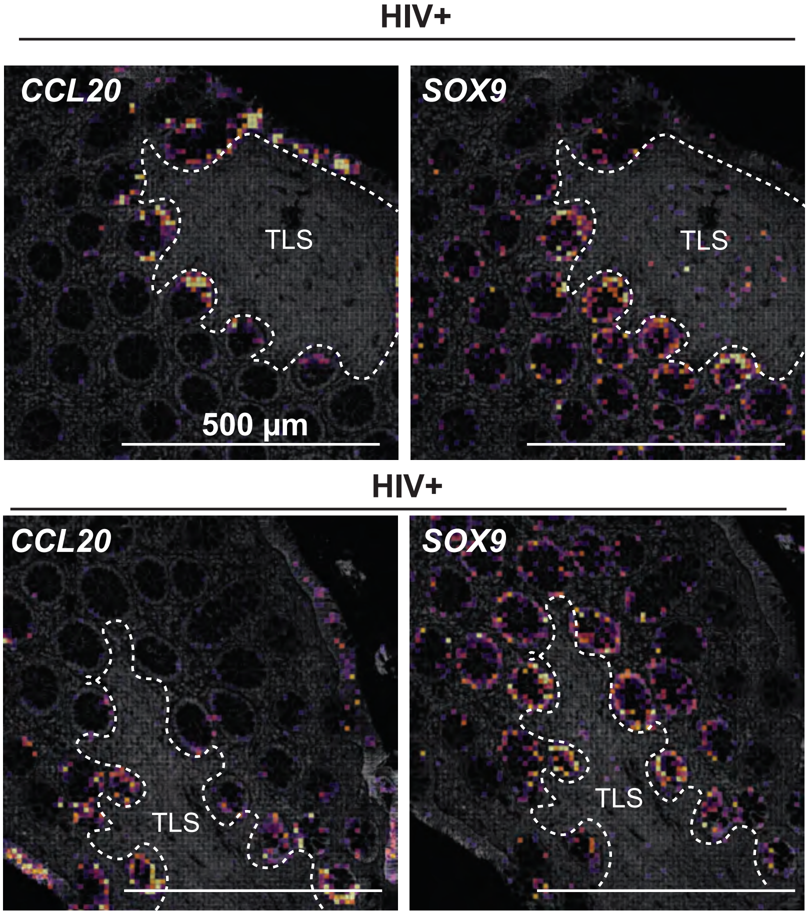


**C**

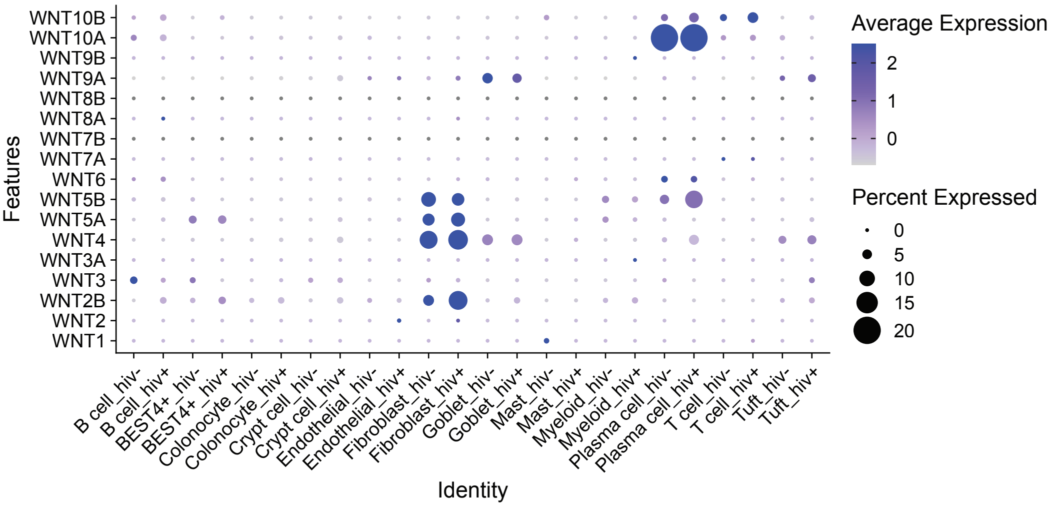

**Supplementary Figure 11. Dysregulated Wnt signaling in TLS-adjacent crypts**

**A.** Plot showing marker genes of inflammatory crypt cells using the FindMarker function of Seurat.

**B.** Representative images of *CCL20* and *SOX9* expression adjacent to TLS in HIV+ biopsies.

**C.** Dotplot showing Wnt ligand gene expression in scRNAseq data from sigmoid colon biopsies split by HIV status. The dot size indicates percent of cells expressing the gene and the dot color represents average expression level.

### Supplementary Figure 12

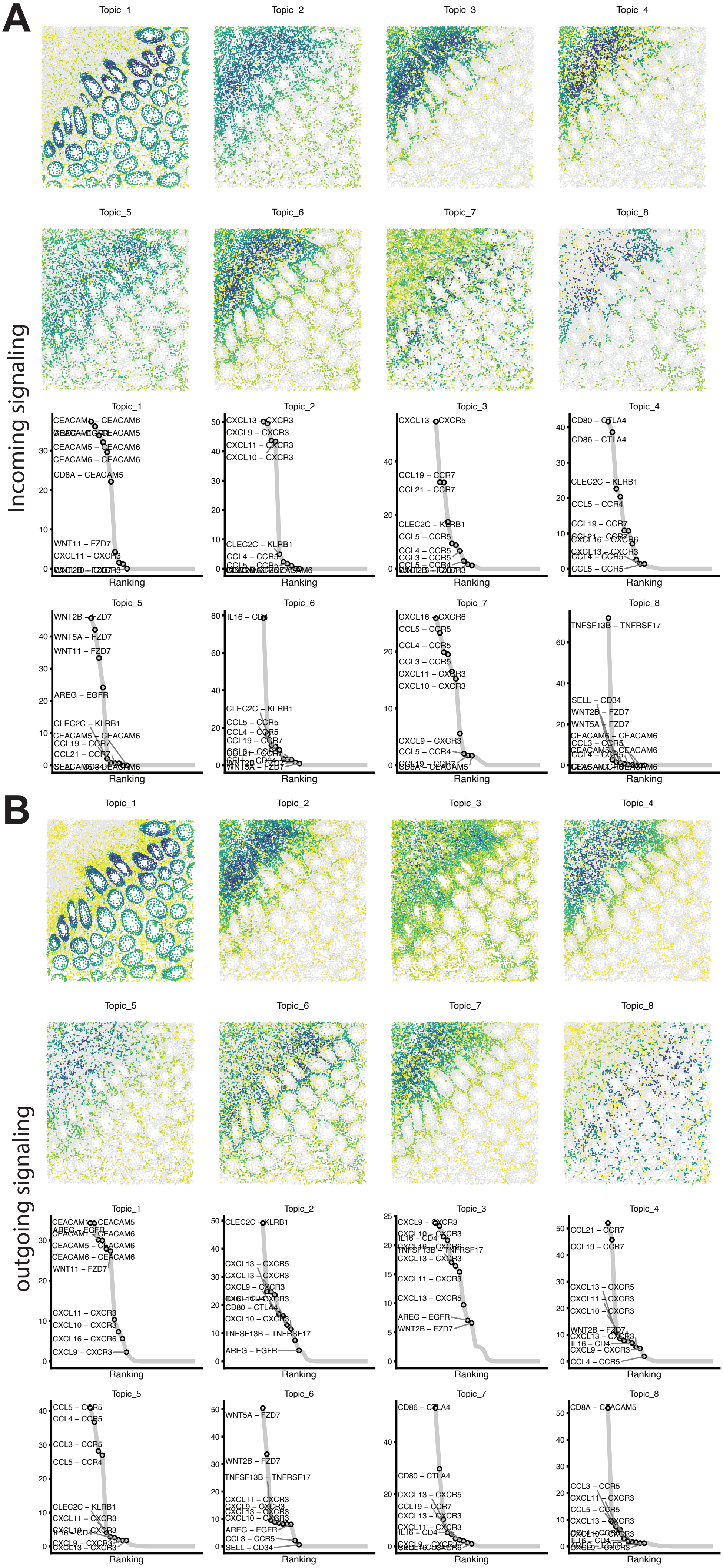

**Supplementary Figure 12. Spatial CellChat analysis of TLS-adjacent epithelial tissue**
Identification of 8 incoming (**A**) and outgoing (**B**) signaling topics in the selected tissue area. Colors represent spatial distribution of topics (top panels) and contributions of individual ligand-receptor interactions to each topic are ranked (bottom panels).

### Supplementary Figure 13

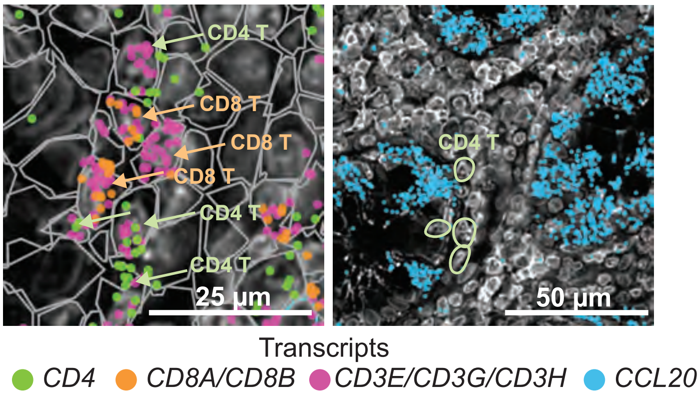

**Supplementary Figure 13. Tissue niche of HIV-p24-positive cell in the sigmoid colon**
Close up images of the HIV-p24-positive area (referring to area 1 in Fig. 6A). Cell borders are shown by grey lines (left) and selected transcripts are shown as colored dots.
